# Sex- and region-stratified single-nucleus transcriptomics reveals a shared inflammatory microglial program with sex differences in magnitude rather than identity in Alzheimer’s disease

**DOI:** 10.64898/2026.12.10.766376

**Authors:** Rana Abdlaziz, Fatma Elnabwy, Karrar AlSaadi, Mazen Yousri, Yaser M. Hassan

## Abstract

**Background:** Women are disproportionately affected by Alzheimers disease (AD), and microglia are central to its pathogenesis. Whether the microglial inflammatory response in AD differs by sex and region is unclear.

**Methods:** We re-analyzed a human microglia single-nucleus RNA-sequencing atlas of the hippocampus (HPC; 86 samples, 66 donors) and prefrontal cortex (PFC; 469 samples, 423 donors). Within each sex, inflammatory (MG2/MG8/MG10) AD microglia were compared with homeostatic (MG0) non-AD microglia, and differentially expressed genes (DEGs) were classified as sex-neutral, sex-specific or sex-dimorphic. Findings were tested with donor-level pseudobulk models, contrasts de-confounding state from diagnosis, and leave-one-donor-out refits.

**Results:** Sex-neutral genes dominated classified DEGs (253 of 311 in HPC; 1,128 of 1,136 in PFC). A 109-gene core changed in the same direction in all four sex-by-region contrasts, comprising chemokines (*CCL3*, *CCL3L1*, *CCL2*), *IL1B*, *S100A8*/*S100A9*, AP-1/EGR/NR4A immediate-early factors and negative-feedback regulators. Donor-level effect sizes agreed with nucleus-level estimates (Spearman ρ 0.83 -0.96), 82 of 85 testable core genes kept their direction, and no gene showed a significant sex-by-condition interaction. Core effects were modestly larger in men in both regions at the donor level (P ≤ 1.6 x 10 ). A post hoc hippocampal subset larger in women (*CCL3* log₂FC 9.45 vs 6.15) kept its direction without reaching donor-level significance. De-confounded contrasts showed a microglial state program present in AD and non-AD donors.

**Conclusion:** Hippocampal and prefrontal inflammatory microglia share a conserved AP-1 chemokine program, largely independent of diagnosis within a state. Sex modulates the magnitude of this program rather than its identity, with modest donor-level differences.

**Highlights:**

׈Sex-neutral genes make up 81% (hippocampus) and 99% (prefrontal cortex) of classified inflammatory-microglia DEGs in Alzheimer’s disease
׈A 109-gene AP-1/EGR/NR4A–chemokine core is concordant across both sexes and regions and keeps its direction at the donor level
׈Known inflammation brakes (*NR4A1*, *NR4A3*, *BCL6*, *BCL3*, *SOCS3*, *DUSP1*) are co-induced within the core
׈Donor-level de-confounded contrasts show a microglial state program shared by AD and non-AD donors, with few diagnosis-dependent genes within a state
׈Sex differences are differences of magnitude: effects are modestly larger in men at the donor level, and no gene shows a significant sex-by-condition interaction

## 1 BACKGROUND

Alzheimer’s disease (AD) is the most common cause of dementia. It is pathologically characterized by amyloid-β plaque deposition, neurofibrillary tangle formation and progressive synaptic and neuronal loss, and its manifestation differs between the sexes [1]. Recent biological and clinical studies provide substantial evidence for sex differences in AD and for their implications for diagnosis, progression and treatment [2, 3].

Sex differences in AD are evident across multiple aspects of the disease. Women have a higher lifetime risk of developing AD and, after diagnosis, generally experience faster cognitive decline and greater brain atrophy than men [4]. Although women’s longer life expectancy increases their likelihood of developing age-related neurodegenerative disorders, longevity alone does not fully explain the higher prevalence of AD among women [5]. Hormonal changes, particularly the decline in estrogen levels after menopause, have been associated with increased disease susceptibility and progression [5]. In addition, genetic factors, especially the apolipoprotein E (*APOE*) ε4 allele, appear to confer a greater risk of AD in women than in men [6]. Despite these findings, the molecular mechanisms underlying sex differences in AD pathology remain incompletely understood.

Genome-wide association studies have repeatedly implicated genes involved in innate immunity, shifting the focus of AD research toward microglia, the brain’s resident immune cells [7]. Microglia play a critical role in AD by responding to amyloid-β and tau accumulation [8]. They transition from a homeostatic state to diverse reactive states that determine their functional responses [9]. Although this activation initially promotes the clearance of pathological protein aggregates, persistent microglial activation contributes to chronic neuroinflammation, excessive inflammatory signaling and progressive neuronal loss through mechanisms such as apoptosis and necroptosis [10]. Increasing evidence indicates that these states are heterogeneous and dynamically regulated throughout development, aging and AD progression [10].

Single-cell and single-nucleus transcriptomics enable high-resolution profiling of gene expression and regulatory networks at the level of individual cell types [11]. Human microglial state dynamics were recently reported in a comprehensive snRNA-seq atlas of approximately 194,000 microglial nuclei from 443 individuals across six brain regions, providing a valuable resource for investigating region- and state-specific changes in AD [12]. These analyses defined 12 distinct microglial transcriptional states and their differential proportions across brain regions, but they did not investigate sex-stratified microglial responses or directly compare the hippocampus and prefrontal cortex, leaving a gap in understanding how sex and brain region jointly shape microglial heterogeneity in AD [12].

In this study, we re-analyzed the snRNA-seq microglial atlas by stratifying the hippocampal and prefrontal-cortex data by sex. Within each sex and region, we contrasted inflammatory microglia from AD donors with homeostatic microglia from non-AD donors, classified the resulting DEGs as sex-neutral, sex-specific or sex-dimorphic, and characterized them by cross-region overlap, quantitative sex-bias, pathway enrichment and gene regulatory network analyses, followed by a comparison with sex-stratified bulk proteomics. Because nucleus-level models treat nuclei rather than donors as the unit of replication, and because the contrast combines microglial state with diagnosis, we then tested the main findings at the donor level with pseudobulk models, de-confounded contrasts, per-state contrasts, composition analyses and leave-one-donor-out refits.

## 2 METHODS

### 2.1 Data source and cohort

Single-nucleus RNA-sequencing (snRNA-seq) data were obtained from a comprehensive atlas comprising approximately 194,000 microglial nuclei from 443 individuals across six brain regions [12]. The atlas defines 12 distinct microglial transcriptional states and describes their differing proportions across brain regions. Prefrontal cortex data were available for 423 individuals, hippocampal data for 86 samples (66 from identified donors; 20 samples lack a subject identifier), and data for four further regions (mid-temporal cortex, angular gyrus, entorhinal cortex and thalamus) for a subset of 48 individuals (Table 1).

**TABLE 1.** Study groups by region, sex and diagnosis in the ROSMAP microglia atlas.

| **Region** | **Sex** | **Diagnosis** | **Samples (n)** | **Donors (n)□** | **Age at death, years (mean ± SD)** | **PMI, h (mean ± SD)** | **Early / late AD samples (n)** |
|---|---|---|---|---|---|---|---|
| **Hippocampus (86 samples; 66 identified donors)** |  |  |  |  |  |  |  |
| HPC | Women | AD | 19 | 19 | 85.5 ± 4.6 | 6.4 ± 2.2 | 10 / 9 |
| HPC | Women | non-AD | 24 | 24 | 86.4 ± 5.7 | 6.8 ± 3.0 | – |
| HPC | Men | AD | 18 | 18 | 87.2 ± 4.7 | 7.4 ± 4.4 | 13 / 5 |
| HPC | Men | non-AD | 25 | 25 | 84.6 ± 6.6 | 7.6 ± 3.8 | – |
| **Prefrontal cortex (469 samples; 423 donors)** |  |  |  |  |  |  |  |
| PFC | Women | AD | 123 | 112 | 89.3 ± 5.6 | 7.7 ± 5.0 | 67 / 56 |
| PFC | Women | non-AD | 115 | 103 | 87.7 ± 7.0 | 7.0 ± 4.5 | – |
| PFC | Men | AD | 103 | 93 | 87.7 ± 5.2 | 7.8 ± 5.6 | 77 / 26 |
| PFC | Men | non-AD | 128 | 115 | 86.0 ± 6.7 | 7.8 ± 8.3 | – |

Note: Samples and donors per group; age at death and PMI are donor-level means ± SD; early/late AD are per-sample counts from the source metadata [12]. Kruskal–Wallis tests across the four sex-by-diagnosis groups: HPC, age P = 0.606, PMI P = 0.788; PFC, age P = 6.95 × 10□□, PMI P = 0.552; PFC age, women with AD versus men with AD, two-sided Mann–Whitney P = 0.0142. □In HPC, 20 of 86 samples lack a subject identifier and are counted as distinct donors (66 identified donors in total). Identified HPC donors per group: 12 women with AD, 18 women without AD, 13 men with AD and 23 men without AD. Microglial nuclei from identified donors (women with AD / women without AD / men with AD / men without AD): HPC 4,182 / 7,471 / 4,255 / 7,862 (23,770 in total, after exclusion of 2,087 nuclei without a donor identifier) and PFC 18,381 / 17,430 / 13,625 / 17,158 (66,594 in total). Nuclei per state are given in Supplementary Table S11. Abbreviations: AD, Alzheimer's disease; HPC, hippocampus; PFC, prefrontal cortex; PMI, postmortem interval; ROSMAP, Religious Orders Study and Rush Memory and Aging Project; SD, standard deviation.

The present study used the hippocampal (HPC) and prefrontal cortex (PFC) data. Diagnosis (AD versus non-AD) was taken from the sample metadata of the source atlas, which classifies samples as non-AD, early AD or late AD [12], and early and late AD samples were pooled as AD.

### 2.2 Microglial state annotation

Nuclei were processed and clustered with the Seurat R package (v5.5.1), with data integration performed by Harmony as implemented in Seurat [13]. Twelve clusters were identified with the Seurat functions FindNeighbors() and FindClusters(). Clusters were annotated to the 12 microglial (MG) states of the source atlas (homeostatic, transitional, inflammatory, lipid-processing, phagocytic, stress-response, glycolytic, antiviral/interferon and cycling) using the published marker genes [12] (Supplementary Table S1). Module scores were computed for each state’s marker list, standardized by z-score transformation across clusters, and the 12 clusters were assigned one-to-one to the 12 predefined MG states with the Hungarian algorithm so as to maximize the total standardized module score [14].

### 2.3 Sex-stratified differential expression analysis and DEG classification

Differential expression analysis was performed within each sex between inflammatory microglia (states MG2, MG8 and MG10, pooled) from AD donors and homeostatic microglia (MG0) from non-AD donors. Cell identities were defined by combining sex, state and diagnosis, and DEGs were detected with FindMarkers in Seurat [13] using a Poisson generalized linear model with age at death as a latent variable (covariate) within each sex. P values were Bonferroni-adjusted (Seurat default; P_adj), and genes with P_adj < 0.05 were retained. The male and female DEG lists were then compared following the XYomics framework for sex-dependent molecular signatures [15], and significant DEGs were classified into three categories:

Sex-neutral DEGs: genes significantly differentially expressed in both women and men (P_adj < 0.05 in each sex), with the change in the same direction in both sexes. No minimum |log FC| was required for this category (smallest observed |log FC|, 0.10).

Sex-specific DEGs: genes significant in one sex (P_adj < 0.05 and |log₂FC| > 0.25) but not in the other (nominal P > 0.5 in the other sex; the stored Bonferroni P_adj of these genes is 1). Genes meeting none of the three definitions (for example, significant in one sex with nominal P ≤ 0.5 in the other) were not classified.

Sex-dimorphic DEGs: genes significantly differentially expressed in both women and men (P_adj < 0.05 and |log FC| > 0.25 in each sex) but with opposite directions of change.

Sex-neutral genes were further stratified by effect size as high-effect (|log FC| > 1.5 in both sexes), low-effect (|log FC| < 0.5 in both sexes) or intermediate. An effect-size filter was then applied in both regions to obtain the final (“filtered”) lists: sex-neutral genes were retained only if high- or low-effect

(intermediate genes were removed), sex-specific genes were retained only if |log FC| in the significant sex was at least twice that in the other sex, and all sex-dimorphic genes were retained. For PFC both the unfiltered (1,967 genes) and filtered (1,136 genes) lists were retained; for HPC only the filtered list (311 genes) was retained. All categorized DEGs are listed in Supplementary Table S2.

### 2.4 Cross-region overlap

Exclusive intersections among the eight category sets (sex-neutral, female-specific, male-specific and sex-dimorphic in each region) were computed and visualized with UpSetR [16]. Genes that were sex-neutral in both HPC and PFC formed the cross-region core (n = 109; Supplementary Table S3). Core genes were ranked by the sum of their four log FC values (two sexes × two regions), and their effect stratum and direction were compared across the four contrasts. As a sensitivity analysis, the overlap was recomputed with the unfiltered PFC list (Supplementary Table S4, Supplementary Figure S1). Overlap of DEGs with the state-marker lists (Supplementary Table S1) was quantified to assess circularity (Supplementary Figure S2).

### 2.5 Quantitative sex-bias analysis

To quantify sex differences in effect size within the shared program, we computed for each sex-neutral gene the difference |log₂FC_F| − |log₂FC_M| (female minus male absolute log₂FC). Within each gene set (all, high-effect and low-effect sex-neutral genes in each region; the 109 core genes and their high- and low-effect subsets in each region),  |log₂FC_F| and  |log₂FC_M| were compared with a two-sided paired Wilcoxon signed-rank test [17] and a sign test, and the correlation between male and female log₂FC was summarized with Spearman [18] and Pearson coefficients. Region dependence was tested on the 38 high-effect core genes by comparing (|log₂FC_F| − |log₂FC_M|) in HPC with the same quantity in PFC (paired Wilcoxon signed-rank test). Two gene sets were defined a priori by function: a chemokine/cytokine set (*CCL2*, *CCL3*, *CCL3L1*, *CCL4* in HPC or *CCL4L2* in PFC, *IL1B*, *CXCR4*, *SOCS3*, *IL4I1*, *S100A8*, *S100A9*) and an immediate-early/AP-1/EGR/NR4A set (*JUN*, *FOSL2*, *EGR1*, *EGR3*, *NR4A1*, *NR4A3*, *GADD45B*, *DUSP1*, *BCL3*, *BCL6*, *CD83*) (Supplementary Table S5, Block F).

Genes with a sex difference in |log FC| above 1 log unit were listed descriptively. Because genes are not independent and the effect sizes derive from cell-level models, these tests are descriptive and their P values are nominal. The consistency of direction of sex-specific genes in the other sex was assessed with a two-sided binomial test against a probability of 0.5. Results are given in Supplementary Table S5.

### 2.6 Enrichment analysis

Over-representation analysis (ORA) was performed with the R package clusterProfiler (version 4.20.0) [19] against Gene Ontology (GO) Biological Process (BP) and Molecular Function (MF) terms [20] and Kyoto Encyclopedia of Genes and Genomes (KEGG) pathways [21], with human gene annotations from org.Hs.eg.db (version 3.19.1). The gene categories of each region (sex-neutral, female-specific, male-specific and sex-dimorphic, filtered lists) and the 109 core genes were analyzed separately against the default genome-wide background. Enriched terms and pathways were identified at a Benjamini–Hochberg false discovery rate (FDR) < 0.05 [22] and visualized with the enrichplot package. Gene set enrichment analysis of GO terms (gseGO) was additionally run on the same lists ranked by log FC (female log FC for sex-neutral and female-specific lists, male log FC for male-specific lists) and is reported with nominal P values only. GO enrichment of the 109 core genes and of the sex-dimorphic lists was recomputed with org.Hs.eg.db/GO.db 3.18 (Supplementary Table S6, Block B).

### 2.7 Network analysis

Prior-knowledge regulatory networks were built with the MetaCore software web tool (v26.3; RRID: SCR_008125) using the Mammalian ResNet database. Interactions were not restricted to brain tissue, so some edges derive from non-brain evidence: 15 exported edges rest on B-cell lymphoma ChIP or cell-line evidence and 9 on putative binding sites (Supplementary Table S7). To select the interactions that are consistent with the Booleanized gene expression states of AD and sex within the microglial states, the genetic-algorithm-based network contextualization approach of Zickenrott et al. [23] was applied to the MetaCore interactions. This approach combines the available gene expression data with network topological information to compensate for the limited regulatory-impact information in interactions collected from the ResNet database. Transcription-factor activity was additionally inferred with decoupleR [24] using CollecTRI regulons [25] on the per-sex log FC of an earlier, unfiltered version of the categorized HPC list (Supplementary Tables S7 and S8; see the limitations in Section 4).

### 2.8 Proteomics data analysis and integration

To assess the transcriptomic findings at the protein level, we re-analyzed the consensus tandem mass tag mass spectrometry (TMT-MS) proteome of the dorsolateral prefrontal cortex from the ROSMAP and Banner Sun Health cohorts [26], following the integration strategy of our previous sex-stratified single-cell study [27]. The batch- and covariate-corrected log relative abundance matrix (8,619 proteins quantified in at least 50% of 488 cases) and the unified trait file were downloaded from the AD Knowledge Portal (Synapse: syn25006611). Donors were classified by final consensus clinical diagnosis as AD (cogdx 4 or 5) or control (cogdx 1); donors with other diagnoses were excluded. Within each sex, missing values were imputed per protein by the group mean, the protein-level AD versus control difference was estimated as the difference of group means (log fold change), and significance was assessed with a two-sided Welch t test per protein with Benjamini–Hochberg correction [22]. Proteins were then classified with the definitions used for the transcriptomic data (Section 2.3): sex-specific (FDR < 0.05 in one sex and nominal P > 0.5 in the other), sex-dimorphic (FDR < 0.05 in both sexes with opposite sign) or sex-neutral (FDR < 0.05 in both sexes with the same sign). No absolute log fold change threshold was applied because TMT ratios are compressed. This yielded 560 classified differentially expressed proteins (DEPs): 225 sex-neutral, 102 male-specific, 230 female-specific and 3 sex-dimorphic (Supplementary Table S10).

Overlap analysis was performed as in our previous study [27]: for each region, the DEGs of each class (Supplementary Table S2; HPC, n = 311; PFC filtered list, n = 1,136; PFC unfiltered list, n = 1,967, as a sensitivity analysis) were intersected by gene symbol with the DEPs of the same class, and additionally with DEPs of any class to capture genes whose sex class differs between transcript and protein. For every overlapping gene, direction concordance was assessed by comparing the sign of the microglial log FC with the sign of the proteomic log FC within each sex (both sexes for sex-neutral and sex-dimorphic genes, the target sex for sex-specific genes), and summarized with two-sided binomial tests against 0.5 and Spearman correlations. The 109-gene core was intersected with the DEP list in the same way.

Because the full list of quantified proteins was not retained with the processed results, over-representation of DEGs among DEPs relative to the quantified background was not tested.

### 2.9 Donor-level (pseudobulk) replication, de-confounded contrasts, composition and sensitivity analyses

Because the nucleus-level models treat nuclei as independent observations, which inflates significance when many nuclei come from the same donor [28, 29], the main findings were re-tested at the donor level. Raw unique molecular identifier counts were summed per donor and microglial state group within each region to form pseudobulk samples. The 2,087 HPC nuclei (8.1% of 25,857) that could not be assigned to an identified donor were excluded, leaving 23,770 HPC nuclei from 66 donors (12 women with AD, 18 women without AD, 13 men with AD and 23 men without AD) and 66,594 PFC nuclei from 423 donors (112, 103, 93 and 115). Pseudobulk samples with fewer than 10 nuclei were excluded (Supplementary Table S11). Five analyses were run in R 4.5.0.

1. Replication contrast. For each region, pseudobulk samples of inflammatory (MG2/MG8/MG10, pooled) nuclei from AD donors and of homeostatic (MG0) nuclei from non-AD donors were analyzed with edgeR (version 4.6.3) [30] using trimmed-mean-of-M-values normalization 31 , the filterByExpr expression filter 32 and quasi-likelihood F tests 33 in a model with one factor combining sex and group. HPC contributed 10 inflammatory-AD and 16 homeostatic non-AD samples in women and 12 and 18 in men, and PFC 79 and 73 in women and 63 and 77 in men. The inflammatory-AD versus homeostatic non-AD contrast was estimated within each sex, and the sex-by-condition interaction was tested as the difference between the two contrasts. P values were adjusted by the Benjamini–Hochberg procedure 22 (FDR). Donor-level categories were assigned with the rules of Section 2.3 applied to FDR and nominal P. Concordance with the nucleus-level results was summarized per category and sex as the number of genes with the same sign and the Spearman correlation 18 between nucleus-level and donor-level log_2_FC. For the 109 core genes, replication was defined as FDR < 0.05 with the nucleus-level direction in all four contrasts, and the donor-level sex bias log FC F − log FC M was tested as in Section 2.5 over the core genes that passed the expression filter, with a paired Wilcoxon signed-rank test 17 of the sex bias between regions over the genes tested in both. Genes expressed in a minority of nuclei fall below the expression filter of this model, so the same quantities were also computed from the model of analysis (2), which retained more genes.
2. De-confounded contrasts. To separate microglial state from diagnosis, pseudobulk samples were formed per donor and state group (MG0 or inflammatory) for all donors, so that each donor contributed up to two samples (113 samples and 6,814 genes in HPC, 587 samples and 4,547 genes in PFC). Counts were transformed with voom [34] and modeled in limma (version 3.64.3) [35] with a design combining sex, diagnosis and state (eight cells) and donor as a random effect through duplicateCorrelation [36] (within-donor correlation 0.378 in HPC and 0.299 in PFC). Within each sex, six contrasts were estimated: the original contrast (inflammatory-AD versus MG0 non-AD), the state contrast (inflammatory versus MG0) within AD donors and within non-AD donors, the diagnosis contrast (AD versus non-AD) within MG0 nuclei and within inflammatory nuclei, and the diagnosis-by-state interaction. The difference between women and men was tested for each contrast (Supplementary Table S13).
3. Per-state contrasts. The replication contrast of analysis (1) was repeated separately for MG2, MG8 and MG10 nuclei of AD donors against MG0 nuclei of non-AD donors (Supplementary Table S14). In HPC, the MG8 and MG10 contrasts rest on four women with AD and on four (MG8) or eight (MG10) men with AD.
4. Composition. For each donor, the share of inflammatory nuclei among all microglial nuclei, the share of MG8 and MG10 nuclei among inflammatory nuclei, and the share of each of the 12 states among all microglial nuclei were modeled with quasibinomial generalized linear models [37] with sex, diagnosis and their interaction (Supplementary Table S15). The P values of the 12 state shares were adjusted per region and term by the Benjamini–Hochberg procedure.
5. Leave-one-donor-out. For the nine post hoc female-biased HPC genes (Section 3.3), the HPC replication contrast was refitted 22 times, each time omitting one of the 22 AD donors that contributed a pseudobulk sample, and log FC F − log FC M and the interaction P value were recorded per refit (Supplementary Table S16). Analyses (1) to (5) used the edgeR and limma FDR, and all P values of the sex-bias and composition tests are nominal.

## 3 RESULTS

### 3.1 A sex- and region-stratified design contrasts inflammatory and homeostatic microglia in 86 hippocampal and 469 prefrontal samples

We analyzed microglial nuclei from the HPC and PFC of the ROSMAP microglia atlas [12] (Figure 1A, Table 1). The HPC dataset comprised 86 samples (66 identified donors) from 19 AD and 24 non-AD women and 18 AD and 25 non-AD men. The PFC dataset comprised 469 samples from 423 donors: 112 AD and 103 non-AD women and 93 AD and 115 non-AD men. Mean age at death was approximately 85–89 years, and the mean postmortem interval (PMI) was approximately 6–8 h in all groups. Age and PMI were balanced across the four sex-by-diagnosis groups in HPC (Kruskal–Wallis P = 0.606 and P = 0.788), as was PMI in PFC (P = 0.552), but age differed in PFC (P = 6.95 × 10 ), with women with AD older than men with AD (P = 0.0142). Age at death was therefore included as a latent variable in the differential expression model. Within each region and sex, we compared nuclei in the three inflammatory states (MG2, MG8 and MG10) from AD donors with MG0 homeostatic nuclei from non-AD donors (nuclei per state, sex and diagnosis for identified donors are given in Supplementary Table S11). The state labels were re-derived by module scoring and Hungarian assignment (Methods) and correspond to the published states of the source atlas [12] by marker-based analogy. Two properties of this design bear on all results that follow. First, the contrast combines a state difference with a diagnosis difference, so state and disease effects cannot be separated. Second, marker genes used to define MG2, MG8 and MG10 (Supplementary Table S1) can reappear as DEGs (Supplementary Figure S2). Both properties are addressed at the donor level in Section 3.4.

**FIGURE 1.**
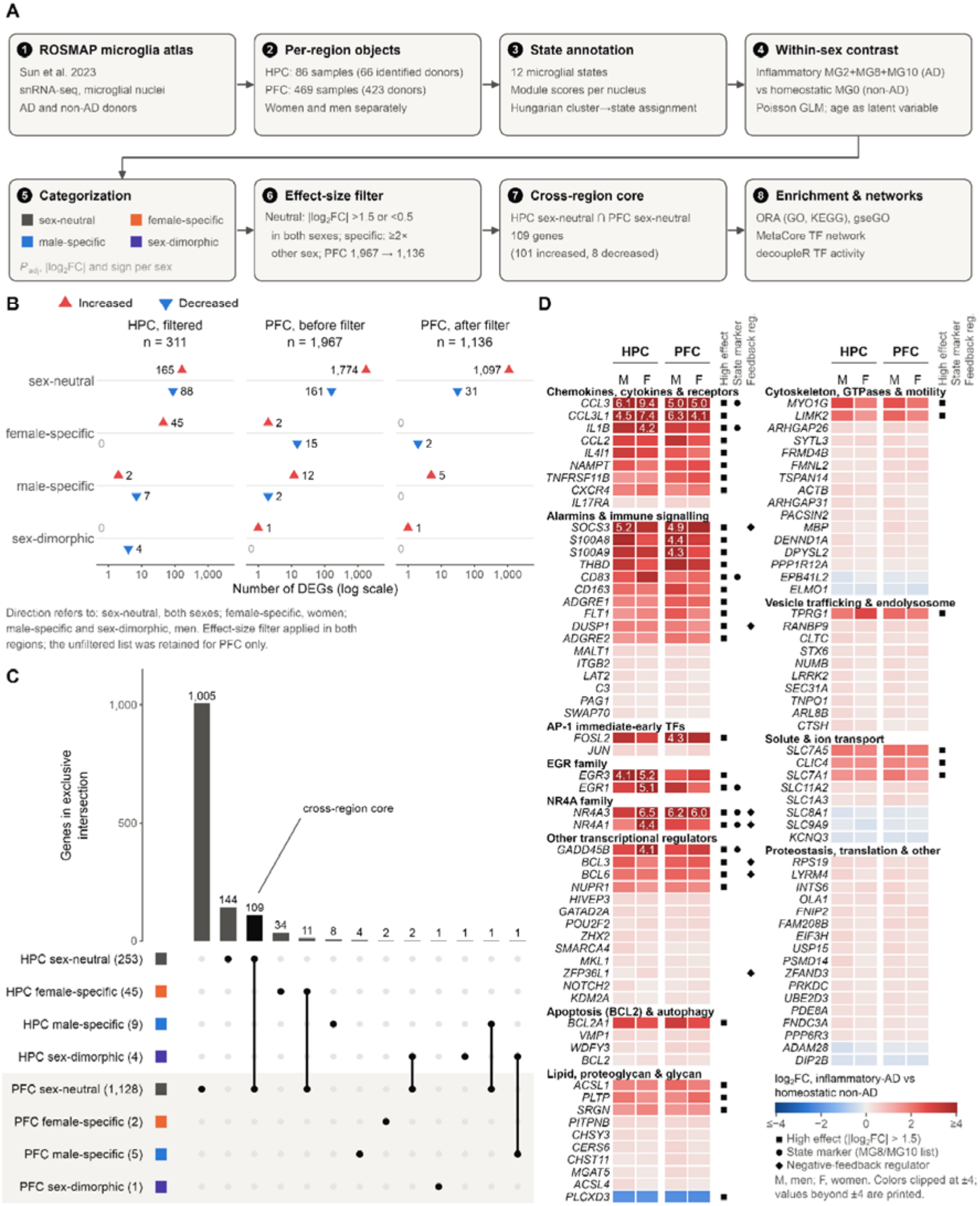
Study design and the sex-neutral inflammatory-AD program in hippocampus and prefrontal cortex. (A) Workflow. Microglial nuclei of the ROSMAP microglia atlas [12] (HPC, 86 samples from 66 identified donors; PFC, 469 samples from 423 donors) were annotated to 12 states by module scores and one-to-one Hungarian assignment of clusters to states; within each region and sex, inflammatory (MG2/MG8/MG10) nuclei from AD donors were compared with homeostatic (MG0) nuclei from non-AD donors (Poisson generalized linear model, age at death as a latent variable); DEGs were categorized as sex-neutral, female-specific, male-specific or sex-dimorphic, filtered by effect size (both regions; only the PFC list was retained before filtering), intersected across regions (109-gene core) and analyzed by enrichment and network methods. (B) Numbers of classified DEGs per category and region (log scale), split into increased (▴) and decreased (▾) genes; PFC is shown before (n = 1,967) and after (n = 1,136) the effect-size filter. Direction refers to both sexes for sex-neutral genes, to women for female-specific genes and to men for male-specific and sex-dimorphic genes. (C) UpSet plot of exclusive intersections among the eight category sets (HPC: sex-neutral 253, female-specific 45, male-specific 9, sex-dimorphic 4; PFC filtered: 1,128, 2, 5, 1); the 109 genes present in both the HPC and PFC sex-neutral sets form the cross-region core. (D) log₂FC of the 109 core genes in the four sex-by-region contrasts, grouped into curated functional blocks and ordered by summed log₂FC within blocks. Colors are clipped at ±4 and values beyond ±4 are printed. Right-hand symbols: ▪ high effect (|log₂FC| > 1.5 in both sexes and regions; n = 38), ● gene present in the curated MG8 or MG10 marker list used for state annotation (n = 7; markers of other lists, e.g., *JUN* in MG6, are not marked), recognized negative-feedback regulator of inflammatory signaling (*NR4A1*, *NR4A3*, *BCL6*, *BCL3*, *SOCS3*, *DUSP1*, *ZFP36L1*). All 109 genes change in the same direction in all four contrasts (101 increased, 8 decreased). Source data: Supplementary Tables S2 and S3. Abbreviations: AD, Alzheimer’s disease; DEG, differentially expressed gene; HPC, hippocampus; log₂FC, log₂ fold change (inflammatory MG2/MG8/MG10 nuclei of AD donors vs homeostatic MG0 nuclei of non-AD donors, within sex); P_adj, Bonferroni-adjusted P value (Seurat FindMarkers); FDR, Benjamini–Hochberg false discovery rate; PFC, prefrontal cortex; TF, transcription factor.

### 3.2 Sex-neutral changes dominate the classified inflammatory-AD response in both regions

After categorization and effect-size filtering, HPC yielded 311 classified DEGs and PFC 1,136 (Figure 1B, Supplementary Table S2). Sex-neutral genes formed the large majority in both regions: 253 of 311 in HPC (165 up, 88 down) and 1,128 of 1,136 in PFC (1,097 up, 31 down). Before the filter, PFC had 1,967 classified genes, of which 1,935 were sex-neutral (1,774 up, 161 down). The higher DEG count in PFC is consistent with its approximately five-fold larger sample. The predominance of sex-neutral genes partly reflects the classification itself: sex-neutral genes required no minimum fold change and were mostly low-effect (|log FC| < 0.5 in both sexes; HPC 201 of 253, PFC 1,038 of 1,128), whereas sex-specific genes required |log FC| > 0.25, nominal P > 0.5 in the other sex and, after filtering, a two-fold sex difference.

#### 3.2.1 A 109-gene cross-region core

The intersection of the HPC and PFC sex-neutral lists defined a cross-region core of 109 genes (Figure 1C, Table 2). All 109 core genes changed in the same direction in all four sex-by-region contrasts: 101 were increased and 8 decreased (Table 2, Figure 1D, Supplementary Table S3). Effect sizes were highly correlated across contrasts (Spearman ρ: men, HPC vs PFC, 0.768, P = 1.88 × 10 ²²; women, HPC vs PFC, 0.876, P = 1.16 × 10 ³ ; PFC, men vs women, 0.890; HPC, men vs women, 0.829; Supplementary Table S5, Block C). Across all sex-neutral genes, the male–female Spearman correlation was 0.907 in HPC (n = 253) and 0.634 in PFC (n = 1,128; Pearson r 0.940 and 0.967; Figure 2A). Thirty-eight genes were high-effect in both regions (37 increased and one, *PLCXD3*, decreased), and 71 were low-effect in both. No gene was high-effect in one region and low-effect in the other. This agreement is, however, partly enforced by the effect-size filter, which removed intermediate effects. Without the PFC filter, the cross-region set comprised 163 genes, of which 162 had a concordant direction (*C22orf34* changed direction between regions) and 54 had an intermediate PFC effect, including *RUNX1*, *FOXP1*, *CDKN1A* and *RELB* (Supplementary Table S4, Supplementary Figure S1). By summed log FC, the most strongly induced core genes were *CCL3* (25.58), *CCL3L1* (22.30) and *NR4A3* (21.89), and the most strongly repressed were *PLCXD3* (−8.52), *DIP2B* (−1.29) and *ELMO1* (−1.20). The core combined chemokines and cytokines (*CCL2*, *CCL3*, *CCL3L1*, *IL1B*, *CXCR4*), alarmins and immune receptors (*S100A8*, *S100A9*, *CD83*, *CD163*, *THBD*), AP-1/EGR/NR4A immediate-early transcription factors and lipid-handling genes (*ACSL1*, *PLTP*, *SRGN*). Notably, the high-effect core also contained six genes with recognized negative-feedback functions in myeloid inflammation (*NR4A1*, *NR4A3*, *BCL6*, *BCL3*, *SOCS3* and *DUSP1*; Figure 1D, Supplementary Table S3), which are considered further in Sections 3.9 and 4. Representative core genes are shown for all four contrasts in Table 3. Several core genes merit individual comment because of their statistical strength, their established links to human microglial phenotypes or their known regulatory function.

**FIGURE 2.**
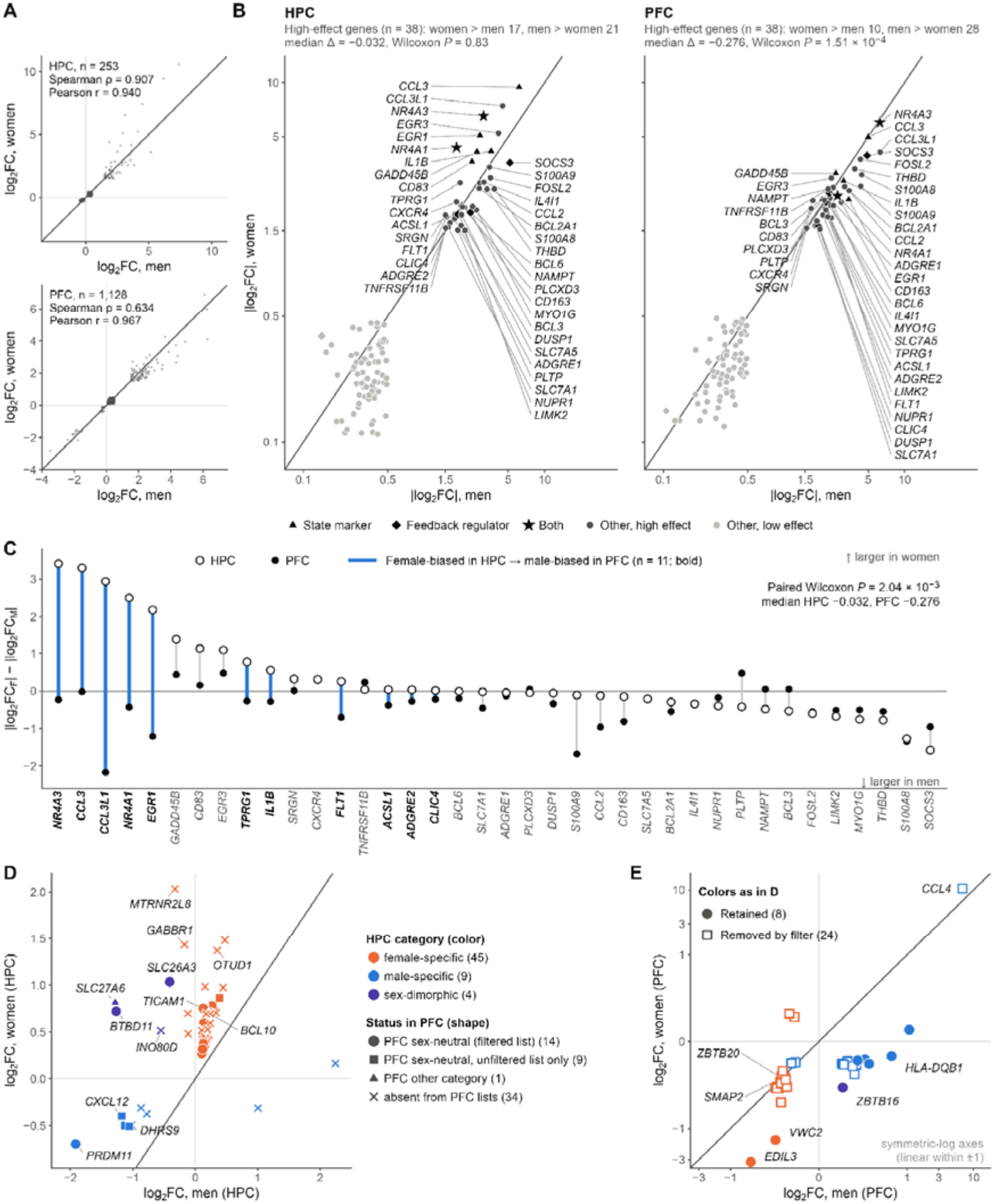
Sex modulates the magnitude, not the identity, of the shared program at the nucleus level. (A) log₂FC in women versus men for sex-neutral genes in HPC (n = 253; Spearman ρ = 0.907, Pearson r = 0.940) and PFC (n = 1,128; ρ = 0.634, r = 0.967); diagonal, identity. (B) |log₂FC| in women versus men (log scale) for the 109 core genes in HPC and PFC; the 38 high-effect genes are labeled; MG8/MG10 state marker, feedback regulator, ★ both, ● other high-effect, light ● low-effect gene. Header statistics: numbers of high-effect genes with the larger effect in women or men, median |log₂FC_F| − |log₂FC_M| and two-sided paired Wilcoxon signed-rank P (HPC 17 vs 21, −0.032, P = 0.83; PFC 10 vs 28, −0.276, P = 1.51 × 10⁻⁴). (C) Sex bias (|log₂FC_F| − |log₂FC_M|) of the 38 high-effect core genes in HPC (open circles) and PFC (filled circles), connected per gene and ordered by the HPC value; blue connectors and bold labels, the 11 genes that are female-biased in HPC and male-biased in PFC (*NR4A3*, *CCL3*, *CCL3L1*, *NR4A1*, *EGR1*, *TPRG1*, *IL1B*, *FLT1*, *ACSL1*, *ADGRE2*, *CLIC4*). Paired Wilcoxon signed-rank test of the sex bias between regions: P = 2.04 × 10⁻³ (medians −0.032 vs −0.276). (D) log₂FC in women versus men for the 58 sex-specific and sex-dimorphic HPC genes, colored by HPC category (female-specific 45, male-specific 9, sex-dimorphic 4) with the marker shape giving the status of each gene in PFC (sex-neutral in the filtered list, 14; sex-neutral in the unfiltered list only, 9; another PFC category, 1 [*SLC27A6*]; absent from both PFC lists, 34). (E) log FC in women versus men for the 8 sex-specific and sex-dimorphic PFC genes retained by the effect-size filter (filled) and the 24 removed by it (open), symmetric-log axes (linear within ±1); by construction, removed genes differ by less than two-fold between the sexes (|log FC| ratio 1.03–1.63; 16 of 24 with the same sign); *CCL4* (women 10.5, nominal P > 0.5; men 6.9), classified male-specific in the unfiltered PFC list, was removed by the ≥2× rule. Source data: Supplementary Tables S2, S3 and S5. Abbreviations: AD, Alzheimer’s disease; DEG, differentially expressed gene; HPC, hippocampus; log₂FC, log₂ fold change (inflammatory MG2/MG8/MG10 nuclei of AD donors vs homeostatic MG0 nuclei of non-AD donors, within sex); P_adj, Bonferroni-adjusted P value (Seurat FindMarkers); FDR, Benjamini–Hochberg false discovery rate; PFC, prefrontal cortex; TF, transcription factor.

**TABLE 2.**
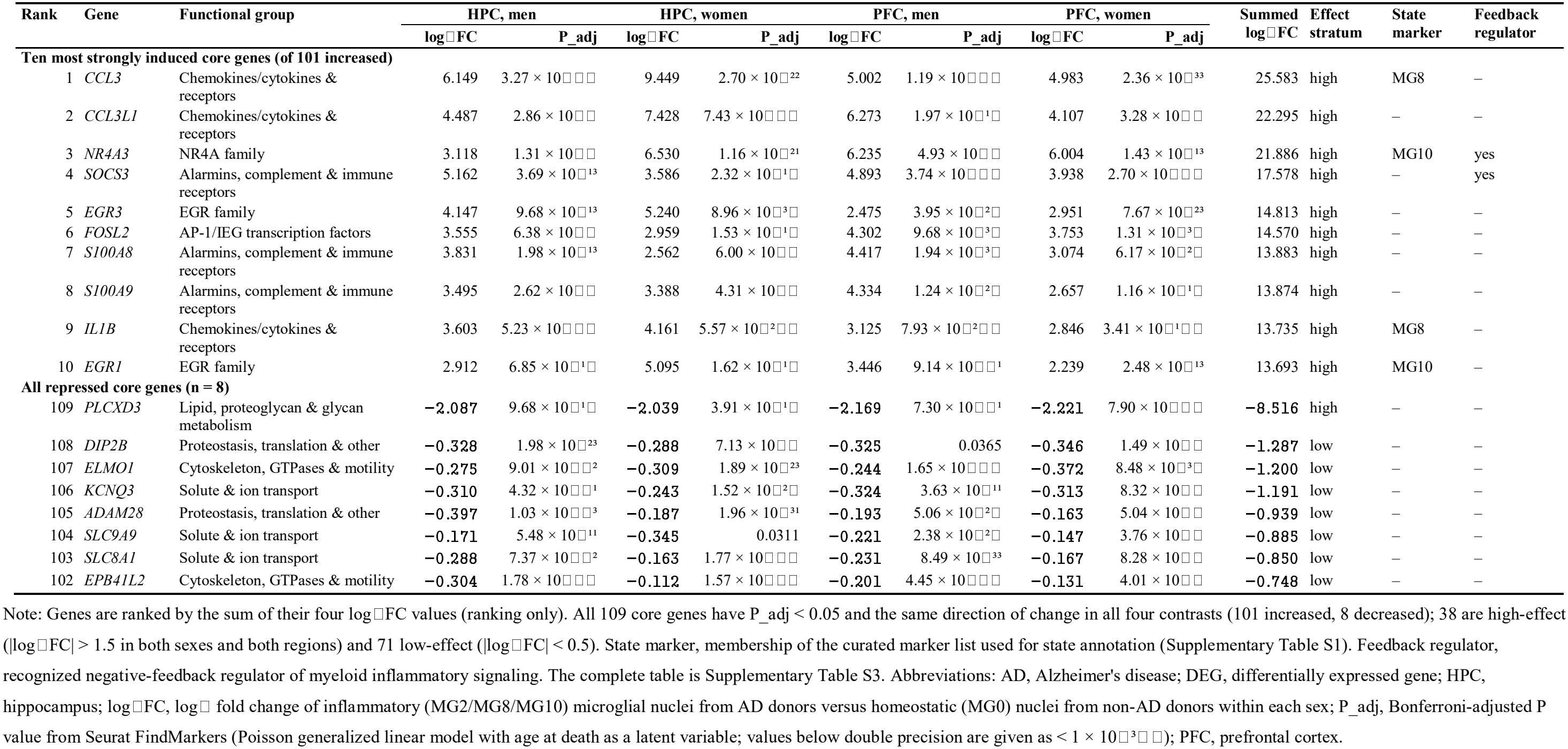
The cross-region core: the ten most strongly induced and all eight repressed core genes in the four sex-by-region contrasts.

| **Rank** | **Gene** | **Functional group** | **HPC, men** |  | **HPC, women** |  | **PFC, men** |  | **PFC, women** |  | **Summed log₂FC** | **Effect stratum** | **State marker** | **Feedback regulator** |
|  |  |  | **log₂FC** | **P_adj** | **log₂FC** | **P_adj** | **log₂FC** | **P_adj** | **log₂FC** | **P_adj** |  |  |  |  |
|---|---|---|---|---|---|---|---|---|---|---|---|---|---|---|
| **Ten most strongly induced core genes (of 101 increased)** |  |  |  |  |  |  |  |  |  |  |  |  |  |  |
| 1 | *CCL3* | Chemokines/cytokines & receptors | 6.149 | 3.27 × 10□□□ | 9.449 | 2.70 × 10<sup>−22</sup> | 5.002 | 1.19 × 10□□□ | 4.983 | 2.36 × 10<sup>−33</sup> | 25.583 | high | MG8 | – |
| 2 | *CCL3L1* | Chemokines/cytokines & receptors | 4.487 | 2.86 × 10□□ | 7.428 | 7.43 × 10□□□ | 6.273 | 1.97 × 10□<sup>1</sup>□ | 4.107 | 3.28 × 10□□ | 22.295 | high | – | – |
| 3 | *NR4A3* | NR4A family | 3.118 | 1.31 × 10□□ | 6.530 | 1.16 × 10<sup>−21</sup> | 6.235 | 4.93 × 10□□ | 6.004 | 1.43 × 10<sup>−13</sup> | 21.886 | high | MG10 | yes |
| 4 | *SOCS3* | Alarmins, complement & immune receptors | 5.162 | 3.69 × 10<sup>−13</sup> | 3.586 | 2.32 × 10□<sup>1</sup>□ | 4.893 | 3.74 × 10□□□ | 3.938 | 2.70 × 10□□□ | 17.578 | high | – | yes |
| 5 | *EGR3* | EGR family | 4.147 | 9.68 × 10<sup>−13</sup> | 5.240 | 8.96 × 10□<sup>3</sup>□ | 2.475 | 3.95 × 10□<sup>2</sup>□ | 2.951 | 7.67 × 10<sup>−23</sup> | 14.813 | high | – | – |
| 6 | *FOSL2* | AP-1/IEG transcription factors | 3.555 | 6.38 × 10□□ | 2.959 | 1.53 × 10□<sup>1</sup>□ | 4.302 | 9.68 × 10□<sup>3</sup>□ | 3.753 | 1.31 × 10□<sup>3</sup>□ | 14.570 | high | – | – |
| 7 | *S100A8* | Alarmins, complement & immune receptors | 3.831 | 1.98 × 10<sup>−13</sup> | 2.562 | 6.00 × 10□□ | 4.417 | 1.94 × 10□<sup>3</sup>□ | 3.074 | 6.17 × 10□<sup>2</sup>□ | 13.883 | high | – | – |
| 8 | *S100A9* | Alarmins, complement & immune receptors | 3.495 | 2.62 × 10□□ | 3.388 | 4.31 × 10□□ | 4.334 | 1.24 × 10□<sup>2</sup>□ | 2.657 | 1.16 × 10□<sup>1</sup>□ | 13.874 | high | – | – |
| 9 | *IL1B* | Chemokines/cytokines & receptors | 3.603 | 5.23 × 10□□□ | 4.161 | 5.57 × 10□<sup>2</sup>□□ | 3.125 | 7.93 × 10□<sup>2</sup>□□ | 2.846 | 3.41 × 10□<sup>1</sup>□□ | 13.735 | high | MG8 | – |
| 10 | *EGR1* | EGR family | 2.912 | 6.85 × 10□<sup>1</sup>□ | 5.095 | 1.62 × 10□<sup>1</sup>□ | 3.446 | 9.14 × 10□□<sup>1</sup> | 2.239 | 2.48 × 10<sup>−13</sup> | 13.693 | high | MG10 | – |
| **All repressed core genes (n = 8)** |  |  |  |  |  |  |  |  |  |  |  |  |  |  |
| 109 | *PLCXD3* | Lipid, proteoglycan & glycan metabolism | −2.087 | 9.68 × 10□<sup>1</sup>□ | −2.039 | 3.91 × 10□<sup>1</sup>□ | −2.169 | 7.30 × 10□□<sup>1</sup> | −2.221 | 7.90 × 10□□□ | −8.516 | high | – | – |
| 108 | *DIP2B* | Proteostasis, translation & other | −0.328 | 1.98 × 10<sup>−23</sup> | −0.288 | 7.13 × 10□□ | −0.325 | 0.0365 | −0.346 | 1.49 × 10□□ | −1.287 | low | – | – |
| 107 | *ELMO1* | Cytoskeleton, GTPases & motility | −0.275 | 9.01 × 10□□<sup>2</sup> | −0.309 | 1.89 × 10<sup>−23</sup> | −0.244 | 1.65 × 10□□□ | −0.372 | 8.48 × 10□<sup>3</sup>□ | −1.200 | low | – | – |
| 106 | *KCNQ3* | Solute & ion transport | −0.310 | 4.32 × 10□□<sup>1</sup> | −0.243 | 1.52 × 10□<sup>2</sup>□ | −0.324 | 3.63 × 10<sup>−11</sup> | −0.313 | 8.32 × 10□□ | −1.191 | low | – | – |
| 105 | *ADAM28* | Proteostasis, translation & other | −0.397 | 1.03 × 10□□<sup>3</sup> | −0.187 | 1.96 × 10<sup>−31</sup> | −0.193 | 5.06 × 10□<sup>2</sup>□ | −0.163 | 5.04 × 10□□ | −0.939 | low | – | – |
| 104 | *SLC9A9* | Solute & ion transport | −0.171 | 5.48 × 10<sup>−11</sup> | −0.345 | 0.0311 | −0.221 | 2.38 × 10□<sup>2</sup>□ | −0.147 | 3.76 × 10□□ | −0.885 | low | – | – |
| 103 | *SLC8A1* | Solute & ion transport | −0.288 | 7.37 × 10□□<sup>2</sup> | −0.163 | 1.77 × 10□□□ | −0.231 | 8.49 × 10<sup>−33</sup> | −0.167 | 8.28 × 10□□ | −0.850 | low | – | – |
| 102 | *EPB41L2* | Cytoskeleton, GTPases & motility | −0.304 | 1.78 × 10□□□ | −0.112 | 1.57 × 10□□□ | −0.201 | 4.45 × 10□□□ | −0.131 | 4.01 × 10□□ | −0.748 | low | – | – |

Note: Genes are ranked by the sum of their four log<sub>2</sub>FC values (ranking only). All 109 core genes have P\_adj < 0.05 and the same direction of change in all four contrasts (101 increased, 8 decreased); 38 are high-effect (|log<sub>2</sub>FC| > 1.5 in both sexes and both regions) and 71 low-effect (|log<sub>2</sub>FC| < 0.5). State marker, membership of the curated marker list used for state annotation (Supplementary Table S1). Feedback regulator, recognized negative-feedback regulator of myeloid inflammatory signaling. The complete table is Supplementary Table S3. Abbreviations: AD, Alzheimer's disease; DEG, differentially expressed gene; HPC, hippocampus; log<sub>2</sub>FC, log<sub>2</sub> fold change of inflammatory (MG2/MG8/MG10) microglial nuclei from AD donors versus homeostatic (MG0) nuclei from non-AD donors within each sex; P\_adj, Bonferroni-adjusted P value from Seurat FindMarkers (Poisson generalized linear model with age at death as a latent variable; values below double precision are given as < 1 × 10□<sup>3</sup>□□); PFC, prefrontal cortex.

**TABLE 3.**
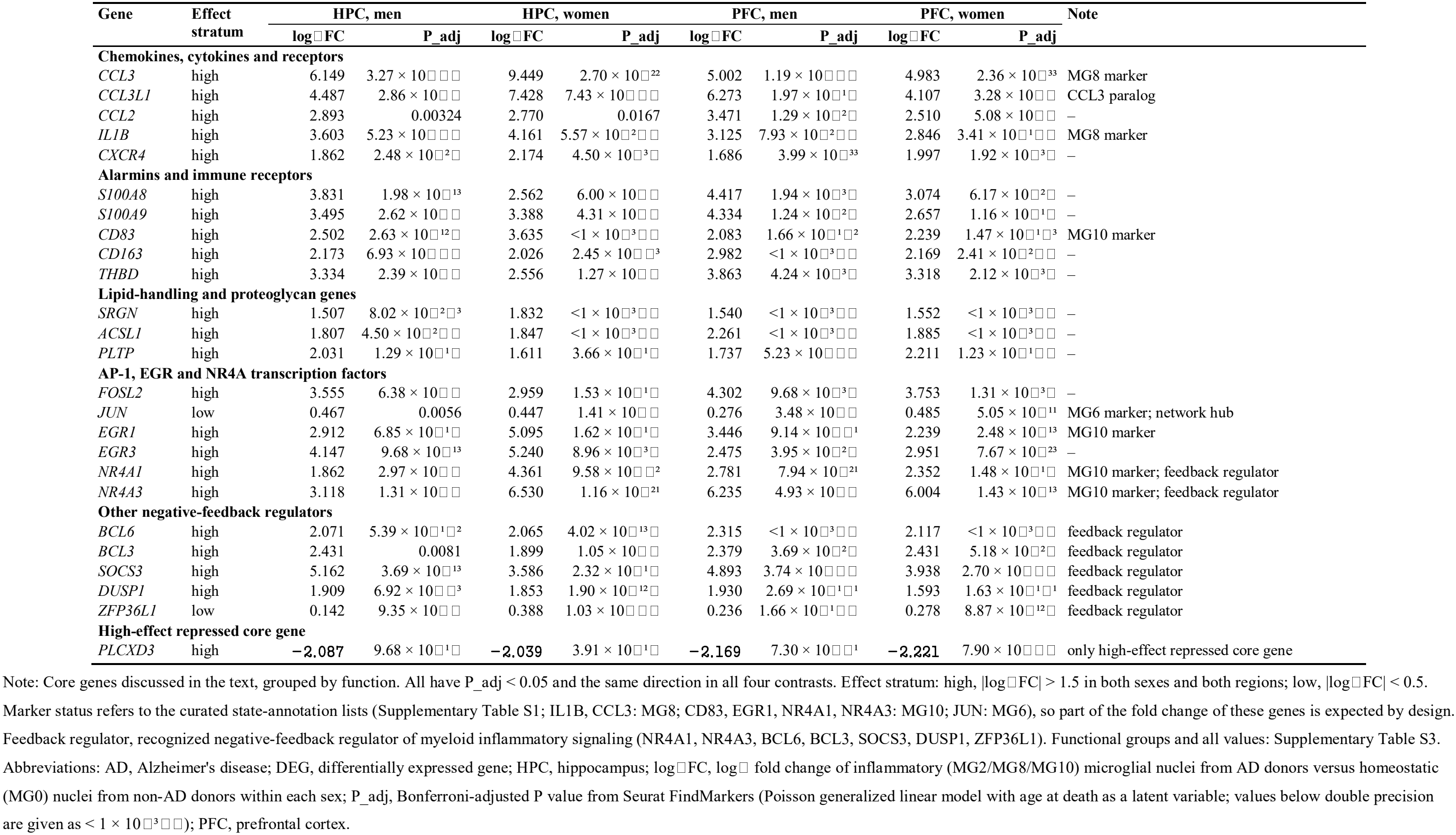
Representative core genes, including the co-induced negative-feedback regulators, in the four sex-by-region contrasts.

#### 3.2.2 Representative core genes

##### Serglycin (*SRGN*)

*SRGN* was the most significant gene in HPC men (in HPC women, it was one of several genes with P_adj < 1 × 10 ³ ) and was induced to a similar extent in both sexes and regions (HPC men log FC 1.507, P_adj = 8.02 × 10 ² ³; HPC women 1.832, P_adj < 1 × 10 ³ ; PFC men 1.540 and women 1.552, both P_adj < 1 × 10 ³ ). Serglycin is an intracellular proteoglycan of immune cells [38]. Among heparan sulfate proteoglycan core proteins, *SRGN* is overexpressed in most areas of the AD brain and co-localizes with tau and amyloid-β pathology [39], and in a mouse stroke model *SRGN* is induced in microglia and amplifies microglial activation through *CD44* [38]. Its strong, sex-balanced induction suggests that a proteoglycan-dependent amplification of microglial inflammation is a common feature of inflammatory-AD microglia in both sexes.

##### Acyl-CoA synthetase long-chain family member 1 (*ACSL1*)

*ACSL1* was likewise induced in women and men (HPC men 1.807, P_adj = 4.50 × 10 ² ; HPC women 1.847, PFC men 2.261 and PFC women 1.885, P_adj < 1 × 10 ³ in the last three contrasts). *ACSL1* microglia are most abundant in *APOE* ε4/ε4 AD brains, and in induced pluripotent stem cell-derived microglia fibrillar amyloid-β induces *ACSL1*, triglyceride accumulation and lipid droplets in an APOE-dependent manner [40]. The sex-neutral induction of *ACSL1* in both regions therefore links the inflammatory-AD signature to the lipid-droplet-accumulating microglial phenotype [40, 41]. ACSL family members have also been linked to estrogen-receptor signaling outside the brain: in human breast cancer, *ACSL1* expression was higher in estrogen receptor (ER)-negative than in ER-positive tumors across the Molecular Taxonomy of Breast Cancer International Consortium (METABRIC) and six further microarray cohorts, and higher in ER-negative MDA-MB-231 than in ER-positive MCF-7 cells [42]. This observation raises the hypothesis that the post-menopausal loss of estrogen–ER signaling may remove a brake on ACSL1-driven lipid-droplet accumulation in female microglia, which could connect sex-hormone status to the *APOE* ε4-associated lipid phenotype. Our data, however, do not show a female-specific *ACSL1* response. Its induction was comparable in both sexes, and *ESR1* itself was co-induced with *ACSL1* in PFC rather than inversely related to it (unfiltered list: men log FC 0.515, P_adj = 3.46 × 10 ³ ; women 0.331, P_adj = 1.22 × 10 ¹³). Testing whether ER activity modulates microglial *ACSL1* and lipid-droplet formation, by estradiol or ER-antagonist treatment of human iPSC-derived microglia exposed to amyloid-β, would clarify whether this link contributes to sex differences in AD.

##### CD83

*CD83* was induced in all four contrasts, with the female effect equal to or larger than the male effect (HPC men 2.502, P_adj = 2.63 × 10 ¹² ; HPC women 3.635, P_adj < 1 × 10 ³ ; PFC men 2.083, P_adj = 1.66 × 10 ¹ ²; PFC women 2.239, P_adj = 1.47 × 10 ¹ ³). *CD83* microglia were associated with AD and tracked plaque and tangle burden in ROSMAP cohorts [43, 44], and an LPL– *CD83* state was described in living cortical biopsies with early AD pathology [45]. Because *CD83* is also an MG10 marker gene used for state annotation in this study, part of its fold change is expected by design.

##### CCL3 and CCL3L1

The chemokine *CCL3* and its paralog *CCL3L1* had the largest summed effects among the core genes (*CCL3*: HPC men 6.149, P_adj = 3.27 × 10 ; HPC women 9.449, P_adj = 2.70 × 10 ²²; PFC men 5.002, P_adj = 1.19 × 10 ; PFC women 4.983, P_adj = 2.36 × 10 ³³. *CCL3L1*: HPC men 4.487, P_adj = 2.86 × 10 ; HPC women 7.428, P_adj = 7.43 × 10 ; PFC men 6.273, P_adj = 1.97 × 10 ¹ ; PFC women 4.107, P_adj = 3.28 × 10 ). *CCL3* and *CCL4* mark chemokine-enriched microglial states in mouse injury models and in human cortical biopsies [45, 46]. They were accompanied in the core by *CCL2* and *IL1B*, which mark the acute inflammatory MG10 state [12], and by the alarmins *S100A8* and *S100A9*, which promote amyloid pathology in mouse models [47].

##### NR4A1, NR4A3 and EGR1

The immediate-early transcription factors *NR4A1*, *NR4A3* and *EGR1* were among the high-effect core genes. *NR4A1* was induced in HPC (men 1.862, P_adj = 2.97 × 10 ; women 4.361, P_adj = 9.58 × 10 ²) and PFC (men 2.781, P_adj = 7.94 × 10 ²¹; women 2.352, P_adj = 1.48 × 10 ¹ ), as were *NR4A3* (HPC men 3.118, P_adj = 1.31 × 10 ; women 6.530, P_adj = 1.16 × 10 ²¹; PFC men 6.235, P_adj = 4.93 × 10 ; women 6.004, P_adj = 1.43 × 10 ¹³) and *EGR1* (HPC men 2.912, P_adj = 6.85 × 10 ¹ ; women 5.095, P_adj = 1.62 × 10 ¹ ; PFC men 3.446, P_adj = 9.14 × 10 ¹; women 2.239, P_adj = 2.48 × 10 ¹³). NR4A orphan nuclear receptors act as brakes on myeloid inflammation: *NR4A1* deletion polarizes macrophages toward an inflammatory phenotype [48], *Nr4a1* acts as a rheostat of microglial activation in central nervous system autoimmunity [49], and the related *NR4A2* trans-represses NF-κB target genes in microglia [50]. *Egr1*, by contrast, is strongly induced in activated microglia but is dispensable for their activation in vivo [51]. Three qualifications apply. All three genes are MG10 marker genes; they are canonical immediate-early genes that may partly belong to the activation signature arising ex vivo and post mortem [52]; and in HPC all three were induced more strongly in women at the nucleus level (donor-level estimates are given in Section 3.4.2).

### 3.3 Sex bias in effect magnitude at the nucleus level

Although male and female effects were strongly correlated, their magnitudes differed at the nucleus level in a region-dependent manner (Figure 2A,B and Supplementary Table S5).

Across all sex-neutral genes, absolute effects were slightly larger in men in both regions (HPC, median |log₂FC_F| − |log₂FC_M| = −0.088, 64 vs 189 genes larger in women vs men, Wilcoxon P = 1.9 × 10⁻¹¹; PFC, −0.023, 473 vs 655, P = 1.5 × 10⁻¹²), a pattern driven mainly by the low-effect genes (see below).

In HPC, the 52 high-effect sex-neutral genes were balanced between the sexes (median |log₂FC_F| − |log₂FC_M| = +0.004; 26 larger in women, 26 larger in men; Wilcoxon P = 0.423), as were the 38 high-effect core genes (−0.032; 17 vs 21; P = 0.830). In PFC, the high-effect program was male-biased, both among the 90 high-effect sex-neutral genes (−0.211; 32 vs 58; P = 6.03 × 10⁻⁴) and among the 38 high-effect core genes (−0.276; 10 vs 28; P = 1.51 × 10⁻⁴). The sex bias of the 38 high-effect core genes differed between regions (median −0.032 in HPC vs −0.276 in PFC; paired Wilcoxon P = 2.04 × 10⁻³). Seventeen of these genes were female-biased in HPC versus 10 in PFC, and 11 had a positive sex difference in HPC and a negative one in PFC (*ACSL1*, *ADGRE2*, *CCL3*, *CCL3L1*, *CLIC4*, *EGR1*, *FLT1*, *IL1B*, *NR4A1*, *NR4A3*, *TPRG1*; Figure 2C); for four of them (*ACSL1*, *ADGRE2* and *CLIC4* in HPC; *CCL3* in PFC) one of the two differences was below 0.05 log units, and six (*CCL3L1*, *EGR1*, *FLT1*, *IL1B*, *NR4A1*, *TPRG1*) changed sign by more than 0.25 log units in both regions. This difference reflected larger male effects in PFC than in HPC (median |log FC| 2.459 vs 2.308; P = 0.0162), whereas female effects did not differ between regions (P = 0.343). Among low-effect sex-neutral genes, male effects were larger in both regions: the female effect was larger for only 38 of 201 HPC genes (P = 6.52 × 10 ¹ ) and 441 of 1,038 PFC genes (P = 4.42 × 10 ¹ ).

Within the balanced HPC high-effect stratum, a subset of immediate-early and chemokine genes showed a female bias of more than 1 log unit: *NR4A3* (women 6.530 vs men 3.118), *CCL3* (9.449 vs 6.149), *CCL4* (10.556 vs 7.399), *CCL3L1* (7.428 vs 4.487), *NR4A1* (4.361 vs 1.862), *EGR1* (5.095 vs 2.912), *GADD45B* (+1.38), *CD83* (+1.13) and *EGR3* (+1.09). Eight of these nine genes are core genes; *CCL4* is not. By contrast, *SOCS3* (men 5.162 vs women 3.586) and *S100A8* (−1.27) were male-biased in HPC. In PFC, these genes were tied, male-biased or only weakly female-biased (*EGR3* +0.48, *GADD45B* +0.44, *CD83* +0.16): *CCL3* (men 5.002, women 4.983) and *NR4A3* (6.235, 6.004) were tied, whereas *CCL3L1* (6.273 vs 4.107; −2.17), *S100A9* (−1.68), *S100A8* (−1.34) and *EGR1* (3.446 vs 2.239) were male-biased; only *F13A1* (+1.09) showed a female bias of more than 1 log_2_ unit. The female-biased HPC subset was identified post hoc. Gene sets defined a priori showed no significant female bias in HPC (immediate-early/AP-1/EGR/NR4A set, median +1.093 but only 6 of 11 genes larger in women, P = 0.123; chemokine/cytokine set, +0.103, 5 of 10 genes, P = 0.492). In PFC, the chemokine/cytokine set was male-biased (−0.663; 2 vs 8 genes; P = 0.0488), and the immediate-early set was not (−0.198; P = 0.465) (Supplementary Figure S3).

Several alternative explanations must be considered. These gene-level tests use effect sizes from cell-level models, and genes are not independent, so the P values are descriptive. Seven of the nine female-biased HPC genes are MG8 or MG10 markers, so the bias could reflect a higher proportion of MG8/MG10 nuclei within the pooled inflammatory compartment in women rather than stronger per-cell induction. Log FC values of 6–10.5 for *CCL3*, *CCL4* and *NR4A3* imply near-zero expression in homeostatic non-AD nuclei, so a larger female log FC could arise from lower baseline detection in women. Detection rates and group means were not retained from the nucleus-level analysis. The instability of such fold changes is illustrated by *CCL4* in PFC, where women had a log FC of 10.51 with nominal P > 0.5 (men 6.85, P_adj = 1.66 × 10 ³ ; unfiltered list). Only 19 women with AD contributed HPC data, and the ex vivo/postmortem immediate-early signature varies strongly between donors [52]. Nucleus numbers were similar between the sexes in the HPC contrast (815 inflammatory nuclei from women with AD and 815 from men with AD, and 2,091 and 2,612 MG0 nuclei from women and men without AD) and were larger in women in PFC (3,504 versus 2,748 inflammatory nuclei and 4,393 versus 4,382 MG0 nuclei, Supplementary Table S11), so unequal nucleus numbers do not explain the larger male effects. The remaining possibilities are addressed at the donor level in Section 3.4.

### 3.4 Donor-level replication, de-confounded contrasts and state composition

#### 3.4.1 The shared program replicates at the donor level

At the donor level (Section 2.9, analysis 1), the inflammatory-AD versus homeostatic non-AD contrast yielded 129 genes at FDR < 0.05 in women and 353 in men among 6,295 tested genes in HPC, and 1,152 and 1,464 among 3,685 genes in PFC (Supplementary Table S12). No gene showed a sex-by-condition interaction at FDR < 0.05 in either region. Donor-level effect sizes agreed closely with the nucleus-level estimates of the classified DEGs (Figure 5A,B). In HPC, 271 of the 311 classified genes passed the expression filter, 263 (women) and 259 (men) kept their sign, and the Spearman correlation between nucleus-level and donor-level log FC was 0.911 in women and 0.961 in men. In PFC, 755 of 1,136 genes were tested, 750 and 752 kept their sign, and the correlations were 0.830 and 0.912. Among the sex-neutral genes, 222 of 230 tested HPC genes and 748 of 753 tested PFC genes kept their sign in women, and 229 and 750 in men (ρ 0.829 to 0.953). The sex-specific genes were less consistent: of the 45 HPC female-specific genes, 30 were tested and all 30 kept their sign in women, but only two reached FDR < 0.05, and of the nine HPC male-specific genes, eight were tested and five reached FDR < 0.05 in men. With the nucleus-level classification rules applied to the donor-level results, HPC yielded 51 sex-neutral, 11 female-specific and 20 male-specific genes, and PFC 925, 10 and 36, so sex-neutral genes again dominated.

Of the 109 core genes, 91 passed the expression filter in HPC and 85 in PFC (Supplementary Table S16, Block A). Of the 91 HPC genes, 88 kept the nucleus-level direction in women and all 91 in men. All 85 PFC genes kept it in both sexes, and 82 of the 85 genes tested in both regions kept it in all four contrasts. Eight genes (*ACSL1*, *BCL6*, *CD83*, *FLT1*, *IL1B*, *NAMPT*, *SLC7A5*, *TPRG1*) reached FDR < 0.05 with the same direction in all four contrasts, and all 15 high-effect core genes tested in PFC were significant in both sexes. The core genes that could not be tested in this model were those with the largest nucleus-level fold changes and the sparsest detection, including *CCL3L1*, *NR4A3*, *SOCS3*, *EGR1*, *EGR3*, *NR4A1*, *S100A8* and *S100A9*. The de-confounded model (Section 2.9, analysis 2) retained 97 core genes in HPC and 90 in PFC. In its original contrast, 94 (women) and 96 (men) of the 97 HPC genes and all 90 PFC genes kept their direction, and 53 PFC genes were significant in both sexes.

#### 3.4.2 The sex bias at the donor level

Across the core genes tested at the donor level, absolute effects were larger in men in both regions, as at the nucleus level (Figure 5C and Supplementary Table S16, Block B). In the edgeR model, 31 HPC genes had the larger effect in women and 60 in men (median |log₂FC_F| − |log₂FC_M| = −0.089, paired Wilcoxon P = 1.6 × 10⁻⁴), and in PFC the numbers were 26 and 59 (−0.062, P = 1.0 × 10⁻⁶). The limma model gave 36 versus 61 in HPC (−0.054, P = 0.023) and 26 versus 64 in PFC (−0.059, P = 2.4 × 10⁻⁶). This pattern was carried by the low-effect genes (edgeR model, HPC 23 versus 48, P = 2.6 × 10⁻⁵, and PFC 23 versus 47, P = 1.2 × 10⁻⁵). For the high-effect core genes, the two models gave different pictures because they tested different genes. In the edgeR model, the 20 high-effect HPC genes were balanced (8 versus 12, median −0.088, P = 0.60), the 15 PFC genes were male-biased (3 versus 12, −0.198, P = 0.030), and the sex bias did not differ between regions over the 15 genes tested in both (P = 0.60). In the limma model, which retained 26 high-effect genes in HPC and 19 in PFC, the HPC genes leaned toward women (16 versus 10, median +0.171, P = 0.063) and the PFC genes toward men (5 versus 14, −0.252, P = 0.073), and the region difference over the 19 genes tested in both was nominally significant (P = 0.029). No core gene showed a sex-by-condition interaction at FDR < 0.05 in either model or region (lowest nominal interaction P in the limma model, 0.030 in HPC and 0.0068 in PFC). The region-dependent sex bias of the nucleus-level analysis (Section 3.3) is therefore reproduced in direction only in the model that retains the sparsely detected immediate-early and chemokine genes, and it is not supported by any gene-level interaction test.

Of the nine post hoc female-biased HPC genes, *CCL3* and *CD83* passed the edgeR expression filter and retained larger effects in women (|log₂FC_F| − |log₂FC_M| = 2.97 and 0.80) with interaction P = 0.26 and 0.36. The limma model tested six of the nine (Figure 5G): *CCL3* (log FC 5.34 in women, FDR = 0.015, versus 2.65 in men, FDR = 0.21), *CCL4* (4.28, FDR = 0.035, versus 2.03, FDR = 0.34), *CCL3L1* (3.99, FDR = 0.0014, versus 1.80, FDR = 0.32), *EGR1* (3.36 versus 2.15), *CD83* (3.20 versus 2.20) and *EGR3* (3.33 versus 2.83) were all induced more strongly in women, with sex differences of 0.50 to 2.69 log units, but the interaction P values ranged from 0.096 to 0.59 and the FDR was 1 for all six. *NR4A1*, *NR4A3* and *GADD45B* were below the expression filter of both models. In the leave-one-donor-out refits (Figure 5F), the female bias of *CCL3* and of *CD83* persisted in 21 of 22 refits each, and that of *EGR1* in all six refits in which the gene passed the filter (interaction P 0.029 to 0.049), so the pattern is not driven by a single donor, but it did not reach significance after multiple-testing correction in any analysis.

#### 3.4.3 The program is a microglial state program shared by AD and non-AD donors

The de-confounded contrasts (Section 2.9, analysis 2, Figure 5D and Supplementary Table S13) separated the two components of the original contrast. In HPC, the state contrast (inflammatory versus MG0) yielded 111 genes in women and 68 in men within AD donors and 425 and 458 within non-AD donors, whereas the diagnosis contrast (AD versus non-AD) yielded no gene at FDR < 0.05 within MG0 nuclei or within inflammatory nuclei in either sex, and the diagnosis-by-state interaction yielded none within either sex and two genes (*CPSF4*, *PROSER1*) for the difference between the sexes. In PFC, the state contrasts yielded 2,015 and 1,996 genes within AD donors and 2,284 and 1,946 within non-AD donors, the diagnosis contrasts 3 (women) and 55 (men) genes within MG0 nuclei and 44 and 33 within inflammatory nuclei, and the interaction none. State effects estimated within AD and within non-AD donors were correlated (Spearman ρ 0.53 to 0.55 in HPC and 0.86 to 0.89 in PFC over all tested genes, Supplementary Figure S7D). The core genes followed the state contrast in both diagnostic groups: of the 97 HPC core genes in this model, 91 to 94 kept their direction in the state contrast within AD and within non-AD donors in each sex, whereas 58 to 86 did so in the diagnosis contrasts, none of which was significant. The same held in PFC, where 89 to 90 of the 90 genes kept their direction in the state contrasts (70 to 75 of them significant) and 34 to 54 in the diagnosis contrasts (at most two significant).

Among the PFC genes that did change with diagnosis within a state, *PTPRG*, *SERPINE1*, *IL15*, *FKBP5* and *APOC1* were increased and *PID1* and *IGF1* decreased in AD donors in at least one sex (Supplementary Table S13). Thus the inflammatory-AD signature characterized in Sections 3.2 and 3.3 is, at the donor level, a microglial state program that is present in non-AD donors as well, and diagnosis adds little within a state.

#### 3.4.4 Per-state contrasts and state composition

The per-state contrasts (Section 2.9, analysis 3, Supplementary Figure S7A and Supplementary Table S14) reproduced the program for each inflammatory state. In PFC, the MG2, MG8 and MG10 contrasts yielded 1,473, 684 and 867 genes at FDR < 0.05 in women and 1,720, 988 and 757 in men. In HPC, with lower power, they yielded 35, 672 and 3 genes in women and 425, 267 and 278 in men. No contrast showed a sex-by-condition interaction at FDR < 0.05. In the HPC MG8 contrast, which rests on four women and four men with AD, eight of the nine female-biased genes were tested and all eight had a larger log FC in women (*CCL3* 11.09 versus 7.89 with interaction P = 0.070, *CCL4* 11.10 versus 8.83, *EGR1* 6.92 versus 5.80, Supplementary Figure S7C), again without a significant interaction.

State composition did not explain the hippocampal female bias (Section 2.9, analysis 4, Figure 5E and Supplementary Table S15). In HPC, neither the share of inflammatory nuclei among all microglial nuclei (mean 0.18 in women with AD, 0.17 in women without AD, 0.18 in men with AD and 0.16 in men without AD, with sex P = 0.38, diagnosis P = 0.72 and interaction P = 0.52) nor the share of MG8 and MG10 nuclei among inflammatory nuclei (0.33, 0.50, 0.47 and 0.46, with P = 0.72, 0.93 and 0.80) differed by sex or diagnosis, and the MG8 plus MG10 share was lowest in women with AD. Among the 12 state shares in HPC, no sex, diagnosis or interaction term reached FDR < 0.05 (nominal P < 0.05 only for the MG0 share, which was lowest in men with AD, and for the diagnosis terms of the MG6 and MG7 shares). In PFC, the MG1 transitional share was lower in AD donors (log odds ratio −0.39, FDR = 0.0026) and in women (−0.29, FDR = 0.044), the MG4 lipid-processing share (+0.34, FDR = 9 × 10;⁴) and the MG10 share (+0.46, FDR = 0.013) were higher in AD donors, and no interaction term was significant (Supplementary Figure S7B).

### 3.5 Male-specific DEGs

Male-specific genes were few in both regions (Table 4). In HPC, seven of the nine were decreased in men, and eight of the nine changed in the same direction in women (binomial P = 0.039), with a median male-to-female |log FC| ratio of 2.75 (Figure 2D). We therefore describe them as male-biased rather than male-exclusive. In the better-powered PFC, four of the nine HPC male-specific genes were sex-neutral (*PRDM11* in the filtered list; *CXCL12*, *MED12L* and *DHRS9* in the unfiltered list). All five PFC male-specific genes were increased in men (Figure 2E). Per-gene values for both sexes are given in Table 4 and Supplementary Table S9.

**TABLE 4.** Sex-specific and sex-dimorphic DEGs in the hippocampus and prefrontal cortex.

| **Gene** | **Men** |  | **Women** |  | **Category and log<sub>2</sub>FC (men / women) in the other region** |
|  | **log<sub>2</sub>FC** | **P_adj** | **log<sub>2</sub>FC** | **P_adj** |  |
|---|---|---|---|---|---|
| **(A) Per-gene statistics** |  |  |  |  |  |
| **HPC, male-specific (n = 9)** |  |  |  |  |  |
| *PRDM11* | **−1.915** | 1.90 × 10□□<sup>1</sup> | **−0.697** | 1 | **PFC sex-neutral, filtered list (−1.729 / −1.573)** |
| *CXCL12* | **−1.178** | 4.31 × 10<sup>−13</sup> | **−0.397** | 1 | **PFC sex-neutral, unfiltered list only (−1.255 / −0.965)** |
| *MED12L* | **−1.126** | 1.69 × 10<sup>−11</sup> | **−0.498** | 1 | **PFC sex-neutral, unfiltered list only (−1.088 / −0.709)** |
| *TATDN3* | **−1.019** | 4.72 × 10<sup>−11</sup> | **−0.495** | 1 | Absent from PFC lists |
| *MCF2* | +1.006 | 1.22 × 10□□ | **−0.312** | 1 | Absent from PFC lists |
| *PFKFB2* | **−0.775** | 3.75 × 10□□ | **−0.374** | 1 | Absent from PFC lists |
| *DHRS9* | **−1.056** | 7.96 × 10□□ | **−0.505** | 1 | **PFC sex-neutral, unfiltered list only (−0.956 / −1.075)** |
| *KCNH5* | +2.246 | 9.37 × 10□□ | +0.164 | 1 | Absent from PFC lists |
| *ESRRB* | **−0.866** | 0.00966 | **−0.311** | 1 | Absent from PFC lists |
| **HPC, sex-dimorphic (n = 4)** |  |  |  |  |  |
| *SLC27A6* | **−1.282** | 4.14 × 10□<sup>1</sup>□ | +0.812 | 1.04 × 10□<sup>2</sup>□ | **PFC male-specific, filtered list (+0.521 / −0.206)** |
| *INO80D* | **−0.551** | 5.22 × 10□□ | +0.516 | 4.73 × 10□□□ | Absent from PFC lists |
| *SLC26A3* | **−0.409** | 6.57 × 10□□ | +1.034 | 8.35 × 10□□□ | PFC sex-neutral, filtered list (+0.141 / +0.191) |
| *BTBD11* | **−1.266** | 1.20 × 10□<sup>1</sup>□ | +0.720 | 0.00899 | PFC sex-neutral, filtered list (+1.524 / +1.627) |
| **PFC, male-specific (n = 5)** |  |  |  |  |  |
| *HLA-DQB1* | +0.823 | 6.67 × 10□□<sup>3</sup> | **−0.167** | 1 | Absent from HPC list |
| *SLC27A6* | +0.521 | 4.88 × 10<sup>−22</sup> | **−0.206** | 1 | **HPC sex-dimorphic (−1.282 / +0.812)** |
| *COL27A1* | +1.074 | 1.51 × 10□□ | +0.136 | 1 | Absent from HPC list |
| *INTS13* | +0.438 | 2.51 × 10□□ | **−0.218** | 1 | Absent from HPC list |
| *NME4* | +0.569 | 0.0134 | **−0.255** | 1 | Absent from HPC list |
| **PFC, female-specific (n = 2)** |  |  |  |  |  |
| *VWC2* | **−0.491** | 1 | **−1.487** | 0.0036 | Absent from HPC list |
| *EDIL3* | **−0.770** | 1 | **−3.258** | 0.00377 | Absent from HPC list |
| **PFC, sex-dimorphic (n = 1)** |  |  |  |  |  |
| *ZBTB16* | +0.271 | 9.74 × 10□□□ | **−0.528** | 5.99 × 10□<sup>3</sup>□ | Absent from HPC list |
| **(B) HPC, female-specific (n = 45; all increased in women)** |  |  |  |  |  |
| Ordered by P_adj in women: *MTRNR2L8*, *FBXO34*, *OTUD1*, *RAB11A*, *G3BP1*, *FILIP1L*, *RPS11*, *PAQR3*, *ZNF331*, *RILPL2*, *AVEN*, *RPL27A*, *SELENOF*, *TRAP1*, *TICAM1*, *LMAN1*, *CBX3*, *GABBR1*, *HINT3*, *NDUFAF7*, *ISCU*, *MAP7D1*, *USP38*, *RPL9*, *TRHDE*, *TROVE2*, *C5orf15*, *SMC1A*, *FZR1*, *KIAA1586*, *BCL10*, *HLX*, *ISG20L2*, *PPP1R15B*, *ZC3H3*, *SLC12A7*, *NDUFA5*, *EMD*, *SLC41A3*, *RPL24*, *RPF2*, *TMA16*, *NSMF*, *LOXL2*, *PA2G4*. P_adj (women) 8.30 × 10□□<sup>3</sup> – 0.0417; same direction in men, 41 of 45 (binomial P = 9.3 × 10□□); median (minimum) women:men \|log<sub>2</sub>FC| ratio, 2.92 (2.10); sex-neutral in PFC, 17 (11 in the filtered and 6 in the unfiltered PFC list). |  |  |  |  |  |

Note: Sex-specific, P\_adj < 0.05 and |log<sub>2</sub>FC| > 0.25 in one sex and nominal P > 0.5 in the other; sex-dimorphic, P\_adj < 0.05 and |log<sub>2</sub>FC| > 0.25 in both sexes with opposite directions. In the non-significant sex, nominal P > 0.5 (classification criterion; the stored Bonferroni P\_adj is 1). In HPC, 7 of the 9 male-specific genes were decreased in men and 8 of 9 changed in the same direction in women (binomial P = 0.039; median men:women |log<sub>2</sub>FC| ratio 2.75). Last column: category and men / women log<sub>2</sub>FC of the gene in the other region (filtered list unless stated); Absent, not in the filtered or unfiltered list of the other region. Full per-region tables: Supplementary Table S9; all values: Supplementary Table S2. Abbreviations: AD, Alzheimer's disease; DEG, differentially expressed gene; HPC, hippocampus; log<sub>2</sub>FC, log<sub>2</sub> fold change of inflammatory (MG2/MG8/MG10) microglial nuclei from AD donors versus homeostatic (MG0) nuclei from non-AD donors within each sex; P\_adj, Bonferroni-adjusted P value from Seurat FindMarkers (Poisson generalized linear model with age at death as a latent variable; values below double precision are given as < 1 × 10□<sup>3</sup>□□); PFC, prefrontal cortex.

#### PR/SET domain 11 (*PRDM11*)

*PRDM11* was the most significant male-specific gene in HPC (men −1.915, P_adj = 1.90 × 10””¹; women −0.697, P_adj = 1). It was also reduced in women, though not significantly, and in PFC it was a high-effect sex-neutral gene that decreased in both sexes (men −1.729, women −1.573). Its function in microglia has not been characterized. However, in the Human Microglia Atlas (HuMicA), *PRDM11* was one of three genes, with *GRID2* and *ADGRB3*, whose high expression defined a distinct subpopulation that the authors annotated as homeostatic (Homeos2), and this expression profile clearly separated Homeos2 from the other microglial subsets [53]. The repression of *PRDM11* in inflammatory-AD microglia of both sexes, which was strongest in the male hippocampus, may therefore reflect a loss of this homeostatic signature.

#### CXCL12

The chemokine *CXCL12* was decreased in HPC men (−1.178, P_adj = 4.31 × 10“¹³; women −0.397, P_adj = 1) and was sex-neutral and decreased in the unfiltered PFC list (men −1.255, women −0.965). *CXCL12* and its receptor *CXCR4* are reduced in the Tg2576 AD mouse model as cognitive deficits begin, *CXCL12* is lower in AD patients than in controls, and *CXCR4* antagonism impairs learning in wild-type mice [54]. Here, by contrast, *CXCR4* was induced in all four contrasts (Table 3), giving a ligand-down, receptor-up pattern in inflammatory-AD microglia that was more pronounced for the ligand in hippocampal men.

#### Dehydrogenase/reductase 9 (*DHRS9*)

*DHRS9*, a stable marker of human regulatory macrophages [55], was decreased in HPC men (−1.056, P_adj = 7.96 × 10”⁴; women −0.505, P_adj = 1) and was sex-neutral and decreased in the unfiltered PFC list (men −0.956, women −1.075). Lower *DHRS9* expression may indicate loss of a regulatory macrophage-like phenotype in inflammatory-AD microglia. *DHRS9* was likewise reduced in xenografted human microglia after lecanemab treatment [56], where it accompanied an Fc-dependent shift toward phagocytic, antigen-presenting and interferon-responsive states without broad induction of inflammatory genes. This suggests that *DHRS9* loss may mark a departure from a regulatory phenotype during microglial activation rather than inflammation per se, although this remains speculative without functional data.

#### HLA-DQB1

In PFC, the most significant male-specific gene was the HLA class II gene *HLA-DQB1*, increased in men (+0.823, P_adj = 6.67 × 10⁻⁴³) but not in women (−0.167, P_adj = 1). In the HLA region, multi-ancestry fine-mapping identified a protective association with AD driven by *HLA-DRB1*\*04 subtypes and linked to fewer tangles [57], and the *HLA-DQB1*\*02 allele is associated with lower tau pathology in AD [58]. Increased MHC class II expression in male microglia is also consistent with the higher antigen-presenting capacity of male mouse microglia [59].

### 3.6 Female-specific DEGs

All 45 female-specific genes in HPC were increased in women (Table 4). Of these, 41 changed in the same direction in men (binomial P = 9.3 × 10 ), although each male estimate had a nominal P > 0.5, and the median female-to-male |log FC| ratio was 2.92 (minimum 2.10; the filter guarantees a ratio of at least 2; Figure 2D). In PFC, 17 of the 45 genes were sex-neutral (11 in the filtered and 6 more in the unfiltered PFC list). We therefore describe these genes as female-biased in magnitude rather than female-exclusive. Two themes emerged among them: translation machinery, and innate-signaling adaptors and modulators.

#### MT-RNR2 like 8 (MTRNR2L8)

*MTRNR2L8* was the most significant female-specific gene (women 2.03, P_adj = 8.30 × 10^−63^; men −0.32, P_adj = 1) and one of four genes with the opposite sign in men. *MTRNR2L8* is a nuclear-encoded paralog of the mitochondrial *MT-RNR2* gene, which encodes the 16S mitochondrial ribosomal RNA and the micropeptide humanin; humanin-like protein 8 differs from humanin by a single residue [60]. Humanin is neuro- and cytoprotective: it protects neurons against a wide range of AD-relevant insults [61, 62], suppresses apoptosis by binding Bax and blocking its translocation to mitochondria [63], and acts through formyl-peptide receptor-like 1, for which it competes with Aβ42, reducing Aβ42 aggregation and its effects on mononuclear phagocytes [64].

Humanin immunoreactivity has been detected in normal and AD human brains, including small, round reactive glial cells in the hippocampus [65], and circulating humanin declines with age in mice and humans [62, 66]. In the Tg2576 mouse model, *mt-Rnr2* was one of the few sex-dimorphic DEGs in the neocortex at an age before plaque deposition and microgliosis [67], and estradiol has been reported to inhibit humanin expression in pituitary cells [68], suggesting one route by which sex hormones could shape this response. In human prefrontal cortex, *MTRNR2L8* was strongly increased in excitatory neurons from individuals with AD pathology, and the AD-associated neuronal subpopulations were enriched in cells from women [11]. Against this background, the female-specific induction of *MTRNR2L8* in hippocampal inflammatory-AD microglia may reflect a sex-biased engagement of a humanin-like protective, anti-apoptotic program. Because reads from the mitochondrial *MT-RNR2* transcript can be assigned to its nuclear paralogs, this signal may also reflect differences in mitochondrial RNA carry-over between nuclei preparations and should be confirmed with mapping-aware quantification.

#### OTUD1

The deubiquitinase *OTUD1* was induced in women (1.37, P_adj = 5.15 × 10 ² ; men 0.35, P_adj = 1). *OTUD1* suppresses LUBAC-induced canonical NF-κB activation and binds KEAP1 [69], and *OTUD1* knockdown in microglia inhibits neuroinflammation and improves cognitive impairment in AD model mice [70]. In a mouse model of sepsis-associated encephalopathy, however, *OTUD1* promoted microglial pyroptosis [71], so its net effect in microglia may be context-dependent.

#### BCL10 and TICAM1

Two adaptors of innate immune signaling were induced more strongly in women. *BCL10* (women 0.69, P_adj = 1.41 × 10 ³; men 0.24, P_adj = 1) is part of the *CARD9*–*BCL10*–*MALT1* signalosome [72]. *CARD9* ablation worsened amyloid-β deposition and altered microglial responses in 5xFAD mice [73], and *MALT1* inhibition reduced NF-κB activation and cytokine release in amyloid-β-stimulated microglial cell lines [74]. *TICAM1*, encoding the TLR adaptor TRIF (women 0.75, P_adj = 1.69 × 10 ; men 0.13, P_adj = 1), routes distinct microglial responses to TLR4 stimulation [75]. *TICAM1* was sex-neutral and increased in PFC (men 0.29, women 0.47).

#### Ribosomal genes

Four ribosomal-protein genes, *RPS11* (women 0.79, P_adj = 2.82 × 10 ¹³; men 0.28), *RPL27A* (0.60, P_adj = 6.49 × 10 ¹ ; men 0.14), *RPL9* (0.70, P_adj = 8.15 × 10 ; men 0.33) and *RPL24* (0.35, P_adj = 1.51 × 10 ²; men 0.15), were among the female-specific genes. This translational theme parallels the ribosome-biogenesis state MG3, the only state whose proportion differed by sex in the source atlas [12], although our re-derived states correspond to the published states only by marker-based analogy. *RPL24* and *RPL27A* were sex-neutral in PFC, as were *TICAM1* and *G3BP1*.

### 3.7 Sex-dimorphic DEGs

Sex-dimorphic genes were rare (Table 4). All four HPC dimorphic genes were decreased in men and increased in women.

#### SLC27A6

*SLC27A6*, encoding the long-chain fatty-acid transporter FATP6 [76], was decreased in HPC men (−1.282, P_adj = 4.14 × 10”¹⁴) and increased in HPC women (+0.812, P_adj = 1.04 × 10”²”). In PFC, it was male-specific and increased in men (+0.521, P_adj = 4.88 × 10”²²; women −0.206, P_adj = 1), the opposite of its HPC male direction. Given the central role of lipid handling in AD-associated microglial states, including lipid-droplet-accumulating microglia [40, 41], these sex- and region-dependent shifts may reflect differences in microglial fatty-acid flux along the disease trajectory. The up-regulation of *SLC27A6* in hippocampal microglia of women suggests sustained fatty-acid uptake that may favor lipid-droplet accumulation and dysfunctional microglial states, in line with the stronger *APOE* ε4 effects [6] and greater neuropathological burden [4] reported in women with AD. These interpretations remain to be tested at the protein and lipid level.

#### ZBTB16

The only dimorphic gene in PFC, *ZBTB16*, was increased in men (+0.271, P_adj_ = 9.74 × 10⁻⁸⁹) and decreased in women (−0.528, P_adj_ = 5.99 × 10⁻³⁴). *ZBTB16* encodes PLZF, which restrains TLR-induced inflammatory gene programs in macrophages by stabilizing a histone deacetylase-containing corepressor complex [77]. It was first characterized as an androgen-responsive gene in the prostate [78] and is glucocorticoid-responsive in human cortical organoids [79]. Its opposite regulation in the two sexes is therefore consistent with sex-steroid-sensitive control of an anti-inflammatory brake, a hypothesis that requires direct testing given the small male effect.

### 3.8 Pathway enrichment analysis

To move from individual genes to coordinated changes in biological processes, we performed over-representation analysis (ORA) on each category list and gene set enrichment analysis (gseGO) on the same ranked lists. Separate analyses for the sex-neutral, male-specific, female-specific and sex-dimorphic genes of each region, and for the 109 core genes, were used to identify processes common to both sexes and processes that may differ between them. ORA results are reported with Benjamini–Hochberg FDR, gseGO results with nominal P values only, and complete results are given in Supplementary Table S6.

Because enrichment used a genome-wide background rather than the genes tested in microglia, the significance of immune terms is likely inflated, and because the input lists were the filtered lists, genes with intermediate sex-neutral effects did not contribute.

#### 3.8.1 Sex-neutral DEGs and the cross-region core

##### Hippocampus

The 253 HPC sex-neutral genes (246 mapped) were enriched in 324 GO-BP terms, of which 287 were dominated by increased genes, 17 by decreased genes (mostly actin- and lamellipodium-related terms) and 20 were balanced (Figure 3A). The leading terms concerned chemotaxis and leukocyte activation: cell chemotaxis (25/241 genes, FDR = 2.01 × 10 ; including *IL1B*, *CCL2*, *CCL3*, *CCL3L1*, *CCL4*, *CXCR4*, *S100A8*, *S100A9*, *EGR3* and *NR4A1*), leukocyte chemotaxis (20/241, FDR = 2.59 × 10 ), positive regulation of leukocyte activation (24/241, FDR = 3.37 × 10 ) and T-cell differentiation (22/241, FDR = 5.11 × 10 ). The 15 enriched GO-MF terms included GTPase activator activity (14/241, FDR = 4.18 × 10 ³), RNA polymerase II-specific DNA-binding transcription factor binding (15/241, FDR = 6.34 × 10 ³; including *NR4A1*, *NR4A3*, *JUN*, *SMARCA4* and *FOXP1*), RAGE receptor binding (3/241, FDR = 0.0168; *FPR1*, *S100A8*, *S100A9*) and Toll-like receptor binding (3/241, FDR = 0.0283; *SYK*, *S100A8*, *S100A9*). Among the 22 enriched KEGG pathways were osteoclast differentiation (11/164, FDR = 3.03 × 10 ³), NF-κB signaling (8/164, FDR = 0.0151; *IL1B*, *CCL4*, *SYK*, *RELB*, *BCL2A1*, *GADD45B*, *MALT1*, *BCL2*), apoptosis (9/164, FDR = 0.0161) and MAPK signaling (14/164, FDR = 0.0171). Consistently, gseGO identified 308 GO-BP terms at nominal P < 0.05, 301 with a positive normalized enrichment score (NES), led by immune system process (NES = 1.41, P = 2.36 × 10 ), and 30 GO-MF terms, including cytokine receptor binding (NES = 1.52, P = 6.0 × 10 ; *CCL4*, *CCL3*, *CCL3L1*, *IL1B*, *CCL2*) and DNA-binding transcription activator activity (NES = 1.53, P = 8.3 × 10 ; *NR4A3*, *EGR3*, *EGR1*, *NR4A1*, *FOSL2*) (Supplementary Figure S4).

**FIGURE 3.**
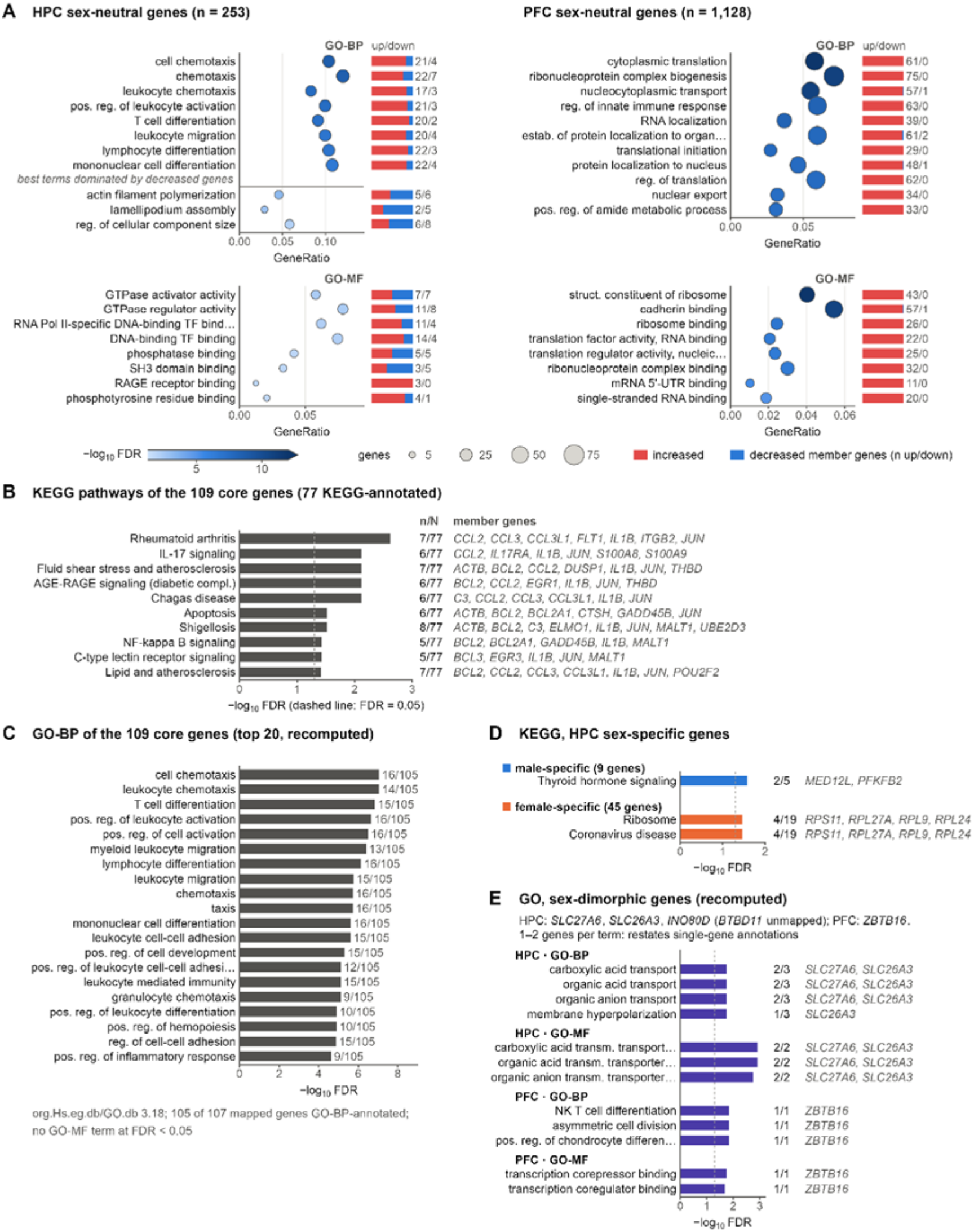
Pathway enrichment of sex-neutral, sex-specific and sex-dimorphic DEGs. (A) GO-BP and GO-MF terms over-represented among HPC (n = 253; 246 mapped) and PFC (n = 1,128; 1,098 mapped) sex-neutral genes (clusterProfiler ORA, genome-wide background, FDR < 0.05): the eight most significant terms per ontology (11 GO-BP terms for PFC) plus, for HPC, the three best terms dominated by decreased genes. Dot position, GeneRatio; dot color, −log₁8 FDR; dot size, gene count; bars, numbers of increased (red) and decreased (blue) member genes (recomputed from the per-sex log₂FC). (B) KEGG pathways enriched among the 109 core genes (77 KEGG-annotated; FDR < 0.05; 10 pathways drawing on 25 unique genes); bar, −log₁8 FDR; n/N and member genes are listed; dashed line, FDR = 0.05. (C) The 20 most significant GO-BP terms of the 109 core genes (recomputed with org.Hs.eg.db/GO.db 3.18; 105 of 107 mapped genes GO-BP-annotated; FDR 8.84 × 10** to 2.38 × 10**); no GO-MF term reached FDR < 0.05. (D) KEGG pathways enriched (FDR < 0.05) among HPC male-specific (n = 9; 5 KEGG-annotated) and female-specific (n = 45; 19 KEGG-annotated) genes, with gene ratios and member genes. (E) GO-BP and GO-MF terms enriched (FDR < 0.05) among the sex-dimorphic genes of HPC (*SLC27A6*, *SLC26A3*, *INO80D*; *BTBD11* unmapped) and PFC (*ZBTB16*), recomputed as in (C); each term rests on one or two genes and restates single-gene annotations. Complete results: Supplementary Table S6. Abbreviations: AD, Alzheimer’s disease; DEG, differentially expressed gene; HPC, hippocampus; log FC, log fold change (inflammatory MG2/MG8/MG10 nuclei of AD donors vs homeostatic MG0 nuclei of non-AD donors, within sex); P_adj, Bonferroni-adjusted P value (Seurat FindMarkers); FDR, Benjamini–Hochberg false discovery rate; PFC, prefrontal cortex. GO-BP/GO-MF, Gene Ontology biological process/molecular function; KEGG, Kyoto Encyclopedia of Genes and Genomes; ORA, over-representation analysis.

##### Prefrontal cortex

The 1,128 PFC sex-neutral genes (1,098 mapped) were enriched in 587 GO-BP terms, all dominated by increased genes (Figure 3A). In contrast to HPC, translation and RNA-processing terms led the ranking, with cytoplasmic translation (61/1,055, FDR = 1.86 × 10 ³¹) and ribonucleoprotein complex biogenesis (75/1,055, FDR = 9.12 × 10 ¹²) at the top, but immune terms were also strongly enriched, including regulation of innate immune response (63/1,055, FDR = 5.23 × 10 ), positive regulation of cytokine production (64/1,055, FDR = 1.40 × 10 ), leukocyte chemotaxis (31/1,055, FDR = 4.98 × 10 ) and positive regulation of inflammatory response (23/1,055, FDR = 6.47 × 10 ). The 82 GO-MF terms were led by structural constituent of ribosome (43/1,068, FDR = 2.96 × 10 ¹³) and cadherin binding (58/1,068, FDR = 1.50 × 10 ¹¹). The 27 KEGG pathways included coronavirus disease (54/628, FDR = 1.89 × 10 ¹³; ribosomal genes together with *IL1B*, *C3*, *CCL2*, *NFKBIA* and *JUN*), ribosome (45/628, FDR = 4.86 × 10 ), protein processing in the endoplasmic reticulum (37/628, FDR = 2.23 × 10 ), lipid and atherosclerosis (33/628, FDR = 3.77 × 10 ), NF-κB signaling (17/628, FDR = 9.24 × 10 ³), apoptosis (19/628, FDR = 0.0279), *TNF* signaling (17/628, FDR = 0.0305) and efferocytosis (20/628, FDR = 0.0499). gseGO identified 732 GO-BP terms at nominal P < 0.05 (663 with positive NES), led by inflammatory response (NES = 2.11, P = 4.59 × 10 ), and 60 GO-MF terms, including signaling receptor regulator activity (NES = 2.12, P = 1.12 × 10 ) and CCR chemokine receptor binding (NES = 1.70, P = 6.13 × 10 ). The translation-led profile in PFC may relate to the ribosome-biogenesis state MG3 [12].

##### Cross-region core

The 77 KEGG-annotated core genes were enriched in 10 overlapping pathways that drew on 25 unique genes (Figure 3B). These comprised rheumatoid arthritis (7/77, FDR = 2.37 × 10 ³; *CCL2*, *CCL3*, *CCL3L1*, *FLT1*, *IL1B*, *ITGB2*, *JUN*), IL-17 signaling (6/77, FDR = 7.72 × 10 ³; *CCL2*, *IL17RA*, *IL1B*, *JUN*, *S100A8*, *S100A9*), fluid shear stress and atherosclerosis, AGE-RAGE signaling and Chagas disease (each FDR = 7.72 × 10 ³), apoptosis and shigellosis (each FDR = 0.0303), NF-κB signaling (5/77; *BCL2*, *BCL2A1*, *GADD45B*, *IL1B*, *MALT1*) and C-type lectin receptor signaling (5/77; *BCL3*, *EGR3*, *IL1B*, *JUN*, *MALT1*), each FDR = 0.0376, and lipid and atherosclerosis (7/77, FDR = 0.0385). *JUN* and *IL1B* each appeared in 9 of the 10 pathways. When GO enrichment of the core was recomputed with the same ORA settings but org.Hs.eg.db/GO.db 3.18 annotations (107 of 109 genes mapped), the 20 most significant GO-BP terms (FDR 8.84 × 10 to 2.38 × 10 ) were led by cell chemotaxis (16/105, FDR = 8.84 × 10 ) and leukocyte chemotaxis (14/105, FDR = 8.86 × 10 ) and comprised leukocyte migration, activation, differentiation and adhesion terms (Figure 3C), whereas no GO-MF term was significant. Thus, the shared program in both regions is characterized by chemotaxis, IL-17, NF-κB and apoptosis-related signaling, with an additional translational component in PFC.

#### 3.8.2 Male-specific DEGs

Male-specific gene sets yielded little robust enrichment. In HPC, no GO-BP or GO-MF term reached FDR < 0.05 (lowest FDR 0.0892 for BP, regulation of axonogenesis, *CXCL12* and *MCF2*; 0.0597 for MF), and the only enriched KEGG pathway was thyroid hormone signaling (2/5, FDR = 0.0260; *MED12L*, *PFKFB2*; Figure 3D). gseGO returned no terms. In PFC, 49 GO-BP and 20 GO-MF terms reached FDR < 0.05, but each was supported by one or two of the five male-specific genes, for example MHC class II receptor activity (*HLA-DQB1*), long-chain fatty-acid transporter activity (*SLC27A6*; both MF terms FDR = 0.0158) and UTP and GTP biosynthetic processes (*NME4*; BP FDR = 0.0313). No KEGG pathway was significant (lowest FDR 0.0701). These terms describe the functions of single genes rather than coordinated pathway changes.

#### 3.8.3 Female-specific DEGs

In HPC, no GO term reached FDR < 0.05 among the 45 female-specific genes (44 mapped). The nominal leaders were cytoplasmic translation and ribosome biogenesis (lowest BP FDR 0.263) and rRNA binding (3/42, FDR = 0.0506) and structural constituent of ribosome (4/42, FDR = 0.0506) for MF. The two enriched KEGG pathways, ribosome and coronavirus disease (each 4/19, FDR = 0.0349), were driven by the same four ribosomal genes (*RPS11*, *RPL27A*, *RPL9*, *RPL24*; Figure 3D). gseGO identified 6 GO-BP and 12 GO-MF terms at nominal P < 0.05, led by cell population proliferation (NES = 1.83, P = 1.85 × 10 ³; *GABBR1*, *EMD*, *LOXL2*, *HLX*, *TICAM1*). Because all genes in this list were increased, a negative NES (mitotic nuclear division, NES = −1.87; *RAB11A* and *SMC1A*) indicates a weaker increase rather than a decrease. In PFC, the 17 GO-BP terms enriched among the two female-specific genes were led by positive regulation of cell-substrate adhesion (2/2, FDR = 7.27 × 10 ; *VWC2*, *EDIL3*), and most other terms, such as negative regulation of BMP signaling, rested on *VWC2* alone. The two GO-MF terms, integrin binding and extracellular matrix structural constituent (FDR = 0.0178), rested on *EDIL3*. Both genes were decreased in women, so these terms describe reduced adhesion-related and BMP-modulating gene expression in female inflammatory-AD microglia, based on two genes.

#### 3.8.4 Sex-dimorphic DEGs

The dimorphic gene sets contained four genes in HPC and one in PFC (Figure 3E). In HPC, carboxylic acid, organic acid and organic anion transport were enriched (*SLC27A6* and *SLC26A3*; 2/3 genes, FDR = 0.0174), together with 46 single-gene BP terms (49 GO-BP terms in total; Supplementary Table S6, Block B), including long-chain fatty-acid import, bicarbonate and chloride transport, and telomere maintenance in response to DNA damage. The MF terms carboxylic acid and organic acid transmembrane transporter activity (2/2 genes, FDR = 1.23 × 10 ³) and organic anion transmembrane transporter activity (FDR = 1.76 × 10 ³) and single-gene terms such as long-chain fatty-acid-CoA ligase and chloride:bicarbonate antiporter activity were also enriched. From their content, the transport and fatty-acid terms derive from *SLC27A6* and *SLC26A3*, and the chromatin and telomere terms from *INO80D*. In PFC, all terms derived from *ZBTB16* alone, including natural killer T-cell differentiation (1/1 gene, FDR = 0.0141) and transcription corepressor binding. These results restate the annotations of individual genes and are not interpreted further.

### 3.9 Gene regulatory network analysis

To identify candidate upstream regulators of the sex-neutral and sex-specific changes, we built prior-knowledge regulatory networks (Section 2.7). We focused on the cross-region core, which is the largest set of genes changed consistently across sexes and regions, and on the HPC sex-specific genes, which were too few in PFC for network construction. In all cases, the edges are database annotations from the literature and indicate possible, not demonstrated, regulation in the present data.

#### 3.9.1 Network of the cross-region core

Network reconstruction for the 109 core genes returned 528 interactions: 163 activating, 46 inhibiting, 313 of unspecified sign and 6 technical, with 485 representing transcriptional regulation. Of the 522 non-technical edges, 392 targeted a core gene and 220 had both ends in the core; the 130 edges to objects outside the core were excluded (Figure 4B, Supplementary Table S7). AP-1 family members had the most annotated core targets (JunD 80, JunB 68, Fra-2/*FOSL2* 58 and c-Jun 40), followed by BRG1/*SMARCA4* (32), *BCL6* (15), *EGR1* (14) and *MKL1* (8) (Supplementary Figure S5). Most JunD edges (103 of 109) cited a single high-throughput study, and JunB edges came mainly from two. JunD and JunB were not core genes, whereas *FOSL2*, *JUN*, *SMARCA4*, *BCL6*, *EGR1*, *EGR3*, *MKL1*, *NR4A1* and *NR4A3* were.

**FIGURE 4.**
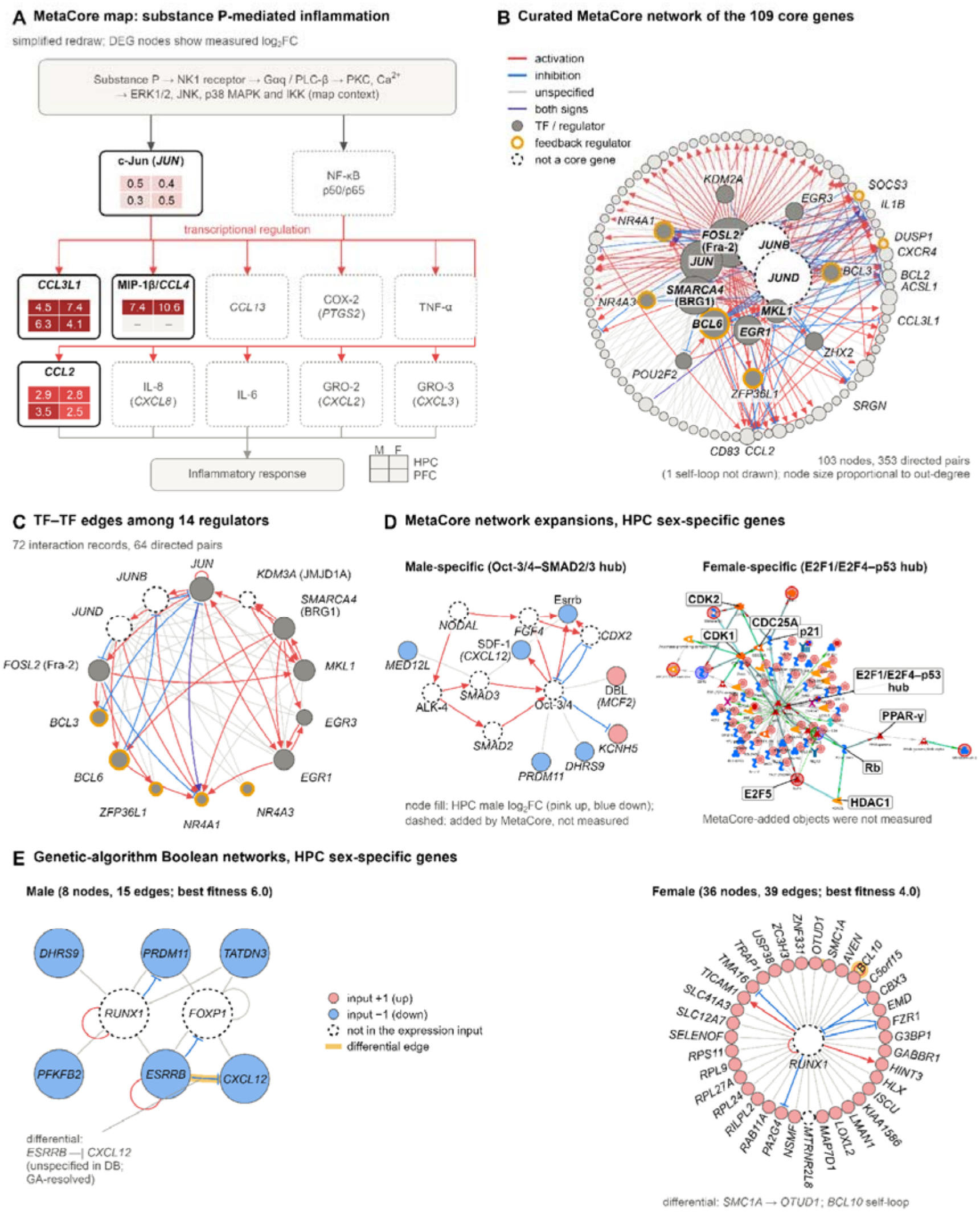
Prior-knowledge regulatory networks of the cross-region core and of the HPC sex-specific genes. (A) Simplified redraw of the MetaCore pathway map “substance P-mediated inflammation”. Upstream signaling from substance P through the NK1 receptor, Gαq/PLC-β, PKC and Ca²⁺ to ERK1/2, JNK, p38 MAPK and IKK is condensed into one box (map context). On the map, c-Jun and NF-κB p50/p65 are annotated as transcriptional regulators of a row of chemokines and cytokines; the individual regulator–target edges are summarized as a shared connector. Solid boxes, nodes that are DEGs in this study, with log_2_FC shown as mini-heatmaps (rows HPC and PFC; columns men and women; color scale as in Figure 1D; –, not in the categorized list of that region): c-Jun (*JUN*), *CCL3L1* and *CCL2* (core genes) and MIP-1β/*CCL4* (HPC sex-neutral; in PFC classified male-specific in the unfiltered list and removed by the effect-size filter). Dashed boxes, map context that are not DEGs in the categorized lists (NF-κB p50/p65, *CCL13*, COX-2/*PTGS2*, *TNF*-α, IL-8/*CXCL8*, IL-6, GRO-2/*CXCL2*, GRO-3/*CXCL3*). (B) Curated MetaCore transcription-regulation network of the 109 core genes (528 exported interactions; 392 non-technical edges targeting a core gene, of which 220 have both ends in the core; 130 edges to objects outside the core excluded), shown as 103 nodes and 353 directed pairs (one *JUN* self-loop not drawn), including the non-core regulators JunB and JunD. Edge color: red, activation; blue, inhibition; gray, unspecified; purple, both signs annotated. Node size scales with out-degree; gray nodes, TFs/regulators; orange outline, feedback regulators; dashed outline, not a core gene. Regulators with most annotated core targets: JunD 80, JunB 68, Fra-2/*FOSL2* 58, c-Jun 40, BRG1/*SMARCA4* 32, *BCL6* 15, *EGR1* 14, *MKL1* 8 (composite sources counted for each member). (C) TF-to-TF subnetwork (72 interaction records, 64 unique directed pairs) among 14 regulators (*JUN*, *JUNB*, *JUND*, *FOSL2*, *EGR1*, *EGR3*, *NR4A1*, *NR4A3*, *BCL3*, *BCL6*, *SMARCA4*, *MKL1*, *ZFP36L1*, *KDM3A*); colors as in (B); self-loops denote autoregulation. (D) MetaCore network expansions of the HPC male-specific genes (left; redrawn from the MetaCore export with edge colors as in B): Oct-3/4 and the NODAL–ALK-4–SMAD2/*SMAD3* axis link *PRDM11*, *MED12L*, *DHRS9*, *MCF2* (DBL) and *KCNH5*, with *SMAD3* and Esrrb upstream of *CXCL12* (SDF-1); node fill, direction of change in HPC men (pink, increased; blue, decreased); dashed outline, object added by MetaCore. Right, MetaCore export of the female-specific expansion with call-outs of its E2F1/E2F4–p53 hub, the cell-cycle module (CDK1, CDK2, CDC25A, p21, Rb, HDAC1), E2F5 and the PPAR-γ branch. Objects added by the database were not measured; both expansions are illustrative. (E) Genetic-algorithm Boolean networks contextualized to the HPC male-specific genes (8 nodes, 15 directed edges; hubs *RUNX1*, *FOXP1*, *ESRRB*; best fitness 6.0) and female-specific genes (36 nodes, 39 edges; *RUNX1* connects to all 35 gene nodes; best fitness 4.0). Red, activating; blue, inhibitory; gray, unspecified edges; node fill, Boolean input state (pink, +1, increased; blue, −1, decreased); dashed outline, node not in the expression input; orange highlight, differential edge resolved by the genetic algorithm (men, *ESRRB* * *CXCL12*; women, *SMC1A* → *OTUD1* and a *BCL10* self-loop). *RUNX1* and *FOXP1* are low-effect sex-neutral genes, not sex-specific DEGs. All edges are database annotations, not measured regulatory activity. Source data: Supplementary Tables S7 and S8. Abbreviations: AD, Alzheimer’s disease; DEG, differentially expressed gene; HPC, hippocampus; log FC, log fold change (inflammatory MG2/MG8/MG10 nuclei of AD donors vs homeostatic MG0 nuclei of non-AD donors, within sex); P_adj, Bonferroni-adjusted P value (Seurat FindMarkers); FDR, Benjamini–Hochberg false discovery rate; PFC, prefrontal cortex; TF, transcription factor.

**FIGURE 5.**
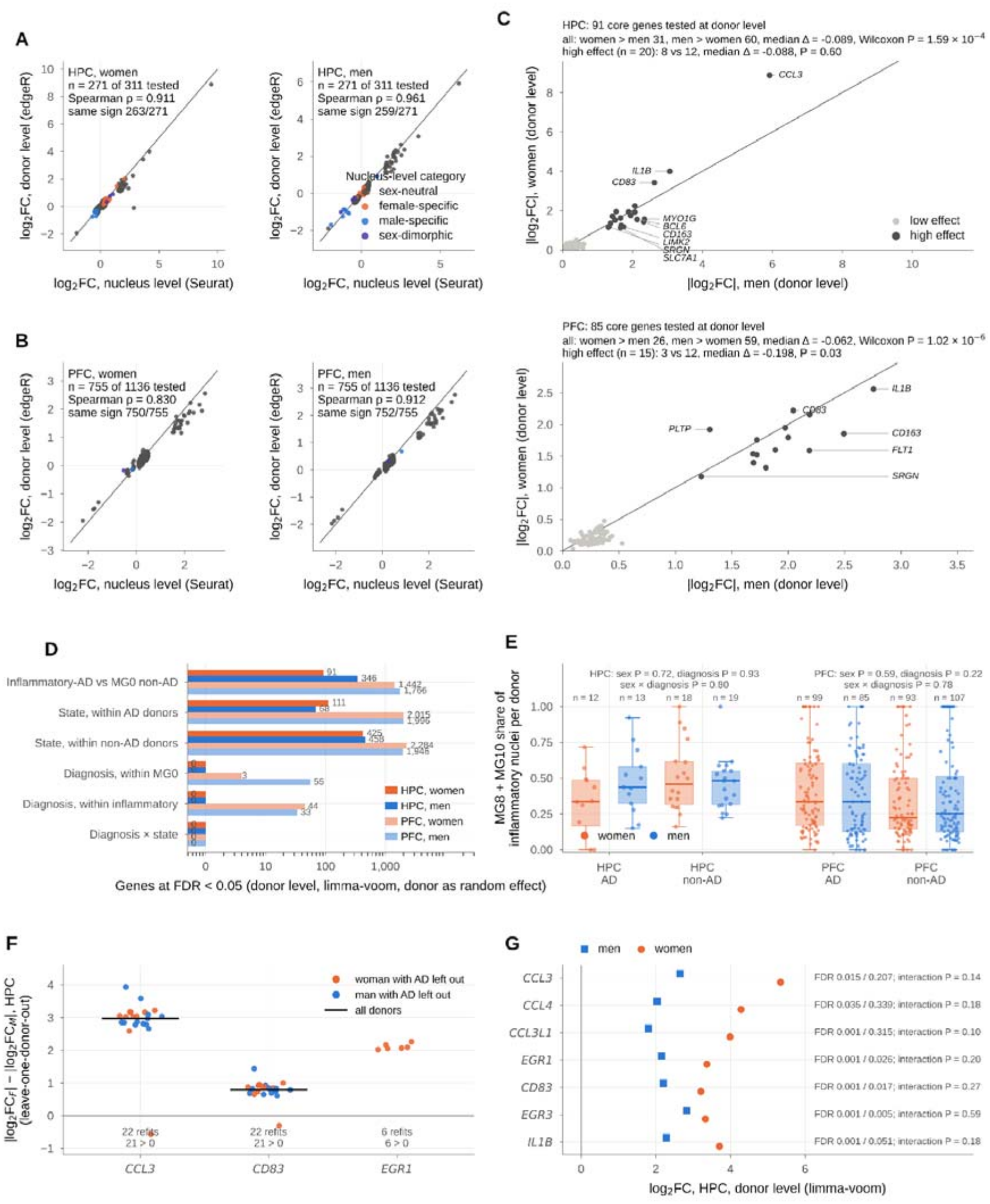
Donor-level replication, de-confounded contrasts and state composition. (A, B) Nucleus-level log FC (Seurat, Section 2.3) versus donor-level log FC (edgeR pseudobulk model, Section 2.9) for the classified DEGs of HPC (A, 271 of 311 tested) and PFC (B, 755 of 1,136 tested), per sex and colored by nucleus-level category. The diagonal is the identity, and the insets give the number of genes tested, the Spearman correlation and the number of genes with the same sign. (C) Donor-level |log FC| in women versus men for the core genes that passed the expression filter (HPC 91, PFC 85). Dark points are high-effect genes, labeled when the sex difference exceeds 0.5 log units and for *CCL3*, *IL1B*, *CD83* and *SRGN*. The headers give the numbers of genes with the larger effect in women or men, the median log FC F − log FC M and the two-sided paired Wilcoxon signed-rank P for all tested core genes and for the high-effect subset. (D) Numbers of genes at FDR < 0.05 in the de-confounded limma-voom model with donor as a random effect, per region and sex, for the original contrast, the state contrast within AD and within non-AD donors, the diagnosis contrast within MG0 and within inflammatory nuclei, and the diagnosis-by-state interaction (log scale, with zero shown at the axis origin). (E) Share of MG8 and MG10 nuclei among inflammatory nuclei per donor by region, diagnosis and sex (box, median and interquartile range, and points, donors with at least one inflammatory nucleus), with P values from quasibinomial models with sex, diagnosis and their interaction. (F) Leave-one-donor-out refits of the HPC edgeR contrast for *CCL3*, *CD83* and *EGR1*, showing |log₂FC_F| − |log₂FC_M| per refit colored by the sex of the omitted AD donor (*EGR1* passed the expression filter in six refits) and, as a horizontal bar, the estimate with all donors. (G) Donor-level log FC (limma-voom original contrast) in women and men for the female-biased HPC genes that passed the expression filter, with the per-sex FDR and the nominal P of the sex difference. Source data: Supplementary Tables S12, S13, S15 and S16. Abbreviations: AD, Alzheimer’s disease. DEG, differentially expressed gene. FDR, Benjamini–Hochberg false discovery rate. HPC, hippocampus. log FC, log fold change (inflammatory MG2/MG8/MG10 nuclei of AD donors vs homeostatic MG0 nuclei of non-AD donors, within sex, unless stated otherwise). PFC, prefrontal cortex.

The network also annotated 72 TF-to-TF interaction records (64 unique directed pairs) among 14 AP-1, EGR, NR4A and other regulators (Figure 4C). For example, c-Jun was upstream of *JUNB*, *JUND*, *FOSL2*, *EGR1*, *NR4A1*, *NR4A3* and itself; *EGR1* and *EGR3* regulated each other; and BRG1 and *MKL1* were upstream of *EGR1*, *EGR3* and *NR4A1*. This arrangement is consistent with a feed-forward AP-1–EGR–NR4A topology, but it is assembled from literature priors, not from measured regulatory activity.

c-Jun. *JUN* itself was a low-effect core gene (HPC men 0.467, P_adj = 5.60 × 10 ³; women 0.447, P_adj = 1.41 × 10 ; PFC men 0.276, P_adj = 3.48 × 10 ; women 0.485, P_adj = 5.05 × 10 ¹¹), whose prominence lies in its connectivity rather than its effect size. Its annotated activating targets in the core included *CCL2* (P_adj HPC men 3.24 × 10 ³, women 1.67 × 10 ²; PFC men 1.29 × 10 ² , women 5.08 × 10 ), *IL1B*, *SOCS3*, *BCL2*, *NR4A1*, *EGR1*, *THBD*, *TNFRSF11B* and *JUN* itself, and *JUN* appeared in 9 of the 10 KEGG pathways enriched in the core. On a MetaCore map of substance P-mediated inflammation, c-Jun and NF-κB p50/p65 connect to a row of chemokines and cytokines (Figure 4A).

Besides c-Jun, only *CCL3L1* (P_adj HPC men 2.86 × 10 , women 7.43 × 10 ; PFC men 1.97 × 10 ¹ , women 3.28 × 10 ), *CCL2* and *CCL4* carried expression data; *TNF*, *CCL13*, *PTGS2*, *CXCL8*, *IL6*, *CXCL2* and *CXCL3* were map context and not DEGs. Independent evidence links this axis to microglial inflammation: in human snRNA-seq data, *KLHL2* decreased along an inflammatory-microglia trajectory, and *KLHL2* loss drove *WNK3*/JNK/c-Jun-dependent inflammation in *APP*/PS1 mice and BV2 microglial cells [80]; c-Jun is more generally recognized as a key transcriptional regulator in neurodegeneration [81].

##### Inhibitory edges of the feedback regulators

The co-induced feedback regulators (Section 3.2.1) had annotated inhibitory edges onto inflammatory core genes. *BCL6* had inhibitory edges to *CCL2*, *CCL3L1*, *IL1B*, *SOCS3*, *BCL2*, *BCL2A1*, *GADD45B* and *JUN*, and *BCL3* and *ZFP36L1* had them to *CCL2*. *NR4A1* and *NR4A3* had no annotated edge to *IL1B* or the chemokines; their inhibitory edges (*NR4A1* to *BCL2* and *NOTCH2*, *NR4A3* to *BCL2*) reflect protein-binding effects on apoptosis rather than inflammatory restraint, so their brake function rests on the literature only. Several of these edges derive from B-cell lymphoma chromatin immunoprecipitation data or putative motif sites, and some inhibitory edges (c-Jun to *CXCR4* and to *BCL3*) contradict the observed co-induction of these genes.

#### 3.9.2 Sex-specific networks in the hippocampus

##### Genetic-algorithm Boolean networks

For the nine HPC male-specific genes, the contextualized network comprised eight nodes and 15 directed edges and was dominated by *RUNX1* (out-degree 6, in-degree 2), *FOXP1* (5 and 2) and *ESRRB* (3 and 3). The best solution had a fitness of 6.0 (Figure 4E). Its only differential edge was an inhibition of *CXCL12* by *ESRRB*, resolved by the genetic algorithm from an unsigned database edge. For the female-specific genes, the 36-node network (39 edges) was dominated by *RUNX1*, which had edges to all 35 female-specific gene nodes (best fitness 4.0). Its differential edges were *SMC1A* regulating *OTUD1* and an autoregulatory *BCL10* edge. Neither *RUNX1* nor *FOXP1* is a sex-specific DEG: both are low-effect sex-neutral genes in HPC (*RUNX1*: men 0.171, women 0.195; *FOXP1*: men 0.156, women 0.243) and were sex-neutral in the unfiltered PFC list. *RUNX1* restrains proliferation of postnatal amoeboid microglia and promotes their transition to a ramified state [82], and it is a predicted regulator of the MG7 state of the source atlas [12]. *RUNX1* is also an MG2 marker gene in our annotation.

*FOXP1* must be down-regulated for monocyte differentiation and macrophage function [83].

##### MetaCore network expansions

The MetaCore expansion of the HPC male-specific genes linked *PRDM11*, *MED12L*, *DHRS9*, *MCF2* and *KCNH5* through Oct-3/4 and the NODAL–ALK-4–SMAD2/*SMAD3* axis, with *SMAD3* and Esrrb upstream of *CXCL12* (Figure 4D). The expansion of the female-specific genes placed a dense E2F1/E2F4–p53 hub with a cell-cycle module (CDK1, CDK2, CDC25A, p21, Rb and HDAC1) and a PPAR-γ branch upstream of most female-specific genes. The cell-cycle connotation resembles the cycling state MG12 of the source atlas and the proliferative, female-enriched FDAMic population [84]. Still, these expansions add database objects that were not measured and are illustrative only.

##### Transcription-factor activity

We ran decoupleR with CollecTRI regulons on the per-sex log FC of the whole categorized HPC list, which consists mostly of sex-neutral genes, and retained edges from the 10 top-ranked TFs to sex-specific targets (Supplementary Table S8; Supplementary Figure S5C). In men, 18 edges linked SP1, *STAT3*, *JUN*, *NFKB1*, *RELA*, *HIF1A* and the NF-κB complex to sex-specific targets; *CXCL12* received seven activating edges despite its decrease in men. In women, seven activating edges linked *RELA* and NF-κB to *BCL10*, *SGK1* and *TICAM1*, CREB1 to *FILIP1L* and AP-1 to *RAB11A*. Several targets (*MAF*, *FOXO1* and *SGK1*) are not in the final HPC lists, indicating that an earlier unfiltered list was used. Because the TFs were selected on the whole, mostly sex-neutral list and *RELA* and NF-κB appeared in both sexes, the sex difference between the two tables arises from the target filter, and we do not interpret these TFs as sex-specific regulators.

### 3.10 Comparison with sex-stratified bulk proteomics

To assess whether the microglial transcript changes are reflected in brain protein abundance, we intersected the sex-classified DEGs of each region with the sex-classified DEPs of the bulk prefrontal-cortex TMT proteome (560 DEPs; Section 2.8; Supplementary Table S10; Supplementary Figure S6). Of the 311 classified HPC DEGs, 13 were DEPs of any class and 5 were DEPs of the same (sex-neutral) class; of the 1,136 classified PFC DEGs, 49 genes (50 DEG–DEP records, because one gene maps to two protein isoforms) were DEPs of any class and 16 were sex-neutral DEPs (Supplementary Figure S6A).

No male-specific, female-specific or sex-dimorphic DEG of either region overlapped with a DEP of the same class, so the sex-specific transcript changes of inflammatory microglia were not reflected as sex-specific protein changes in the bulk cortex. The two female-specific HPC DEGs that were DEPs at all (*ISCU* and *NDUFAF7*, increased in women at the transcript level) were decreased in both sexes at the protein level.

Among the same-class sex-neutral genes, direction agreed in both sexes for 3 of 5 in HPC and 5 of 16 in PFC (Supplementary Figure S6B,C). *HSPB1* was increased in all four microglial contrasts (HPC log FC 2.14 in men and 1.56 in women; PFC 0.57 and 0.73, intermediate stratum) and in the proteome of both sexes (protein log FC +0.25, FDR = 0.018 in men; +0.23, FDR = 1.5 × 10 in women). *SLC4A7* (RNA −0.37/−0.37; protein −0.20, FDR = 0.013 and −0.19, FDR = 6.6 × 10”⁴) and *RASAL2* (RNA −0.20/−0.18; protein −0.07, FDR = 0.025 and −0.05, FDR = 1.3 × 10”³) were decreased in both data types in HPC. In PFC, *APP* (RNA +0.31/+0.25; protein +0.15, FDR = 0.014 and +0.09, FDR = 5.5 × 10 ³), *DHX15*, *IVNS1ABP*, *MORF4L2* and *TMEM30A* were increased in both sexes at both levels. The remaining same-class genes changed in opposite directions, most notably the ribosomal protein transcripts *RPL10*, *RPL11*, *RPL18* and *RPS3* and *GK* (RNA +1.63/+1.85), which were increased in microglia but decreased in the bulk proteome of both sexes. Across all overlapping genes, sign concordance did not exceed chance (HPC: 6 of 13 in men, 8 of 13 in women; PFC: 20 of 50 and 18 of 50 records; binomial P ≥ 0.06). In the sensitivity analysis with the unfiltered PFC list, 81 genes overlapped, 33 in the same class and 10 concordant in both sexes, adding *HSPB1*, *STAT3*, *CYTH1*, *ITGAV* and *MGLL* to the concordant set.

Only one of the 109 core genes was a DEP: *CERS6*, increased in microglia of both sexes in both regions, was increased at the protein level in women only (log FC +0.04, FDR = 0.045; men FDR = 0.90). The chemokines, *IL1B*, *S100A8*/*S100A9* and the immediate-early transcription factors of the core were absent from the DEP list.

## 4 DISCUSSION

This study stratified 423 PFC donors and 86 HPC samples (66 identified donors) from a human microglia snRNA-seq atlas by sex to examine how sex and brain region shape the transcriptional response of inflammatory microglia in AD. Combining sex-stratified differential expression with cross-region overlap, quantitative sex-bias, pathway enrichment and prior-knowledge network analyses, and testing the results at the donor level with pseudobulk, de-confounded, per-state, composition and leave-one-donor-out analyses, we found that the classified inflammatory-AD response is dominated by a program shared by women and men in both regions, that this program is a microglial state program present in AD and non-AD donors, that sex modulates the magnitude rather than the identity of the program with differences that are modest at the donor level, and that genes classified as sex-specific are few and mostly quantitative.

At the gene level, a core of 109 genes changed in the same direction in all four sex-by-region contrasts, with high cross-contrast correlations (Spearman ρ 0.77–0.89), and direction concordance held for 162 of 163 genes when the effect-size filter was relaxed. At the donor level, the effect sizes of the classified DEGs correlated with the nucleus-level estimates (Spearman ρ 0.83 to 0.96), 82 of the 85 core genes tested in both regions kept their direction in all four contrasts and eight were significant in all four, so the core is not an artifact of nucleus-level pseudoreplication [28, 29]. Previous sex-stratified single-cell studies reported substantial sex differences in AD-associated transcription, mainly in PFC glia [27, 85]. Our results do not contradict these reports but indicate that, for the contrast between inflammatory-AD and homeostatic non-AD microglia, the dominant signal is common to both sexes, and sex differences are mostly differences of degree. The core also connects human microglial phenotypes that have largely been described separately: chemokine-enriched *CCL3*/*CCL4* states [45, 46], *CD83* microglia [44], lipid-droplet-accumulating *ACSL1* microglia [40], SRGN-induced microglial activation and *SRGN* accumulation in AD brain [38, 39] and *S100A8*/S100A9-associated amyloid pathology and microglial activation [47, 86]. This convergence suggests that these phenotypes may be facets of one inflammatory program rather than independent states, although pooled differential expression cannot show whether they co-occur within the same nuclei. The induction of *CD163* may reflect a contribution of border-associated macrophages or a *CD163* amyloid-responsive microglial state [87].

Several of the most strongly induced sex-neutral genes are not inflammatory effectors but known negative regulators of inflammation. *NR4A1* maintains a non-inflammatory microglial state, and its deletion causes spontaneous microglial and macrophage activation [49]. The related *NR4A2* trans-represses NF-κB in microglia through CoREST [50]. *BCL6* opposes NF-κB at shared enhancers [88], *BCL3* stabilizes repressive p50 homodimers [89], *SOCS3* provides feedback on *STAT3* [90] and *DUSP1*/MKP-1 restrains microglial activation in AD models [91]. Their co-induction leads us to hypothesize that the inflammatory-AD signature is an activated program that carries its own restraints. This hypothesis fits the behavior of the acute IL1B-high MG10 state of the source atlas, which resolved within 120 h in vitro [12], and the observation that *Egr1*, although strongly induced in activated microglia, is dispensable for their activation in vivo [51]. If correct, broad suppression of inflammatory microglia could also remove endogenous brakes, an implication that warrants testing before therapeutic targeting. Brake activity was, however, inferred from the literature and not measured. *NR4A1*, *NR4A3*, *DUSP1* and *SOCS3* are canonical immediate-early or stress genes that may partly reflect the ex vivo/postmortem signature [52], and *NR4A1* and *NR4A3* are MG10 markers. An explicit overlap analysis with the published artifact signature, including these genes, is therefore required. The de-confounded contrasts add that this program is a property of the inflammatory states themselves: it was present in non-AD donors as well, the diagnosis-by-state interaction identified no gene within either sex, and within a state few genes differed by diagnosis. The label inflammatory-AD therefore describes the contrast rather than a disease-specific program, and the question for AD becomes whether, how often and for how long microglia enter these states rather than what they express once there. In PFC, the MG10 share was higher in AD donors, whereas the pooled inflammatory share did not differ by diagnosis in either region.

Sex differences resided mainly in how strongly the shared program was induced. Across all sex-neutral genes and across the core, absolute effects were slightly larger in men in both regions, and this was the one sex difference that replicated at the donor level in both pseudobulk models. The region-dependent pattern of the high-effect genes at the nucleus level, balanced in HPC with a post hoc female-biased subset of immediate-early genes and the chemokines *CCL3*, *CCL4* and *CCL3L1*, and male-biased in PFC, was reproduced in direction only in the donor-level model that retained these sparsely detected genes, with a nominal region difference (P = 0.029) and no significant interaction for any gene. The female bias of *CCL3*, *CCL4*, *CCL3L1*, *EGR1* and *CD83* in the hippocampus was stable across leave-one-donor-out refits and was present in the MG8 contrast, and the composition analysis excluded a higher MG8/MG10 share in women as its cause, so it is not an artifact of a single donor or of state composition, but with 12 women and 13 men with AD in the hippocampal cohort it remains a hypothesis. If confirmed in larger cohorts, it would be consistent with the sex differences in hippocampal volume and its age- and *APOE* ε4-related decline [92], the female-biased inflammatory and senescent microglial phenotypes of the aging mouse hippocampus [93], the faster progression of female microglia toward the amyloid-response state [94], and the stronger mediating role of microglial activation in the amyloid-to-tau relationship in women [95]. The male bias in PFC parallels reports that male microglia have higher antigen-presenting capacity and purinergic reactivity [59] and that, in an *APOE* ε4 tauopathy model, XY sex chromosomes heightened the microglial interferon response and tau-induced demyelination through X-linked *Tlr7* [96]. The largest nucleus-level log FCs imply near-zero baseline expression, and the donor-level models could not test *NR4A1*, *NR4A3* and *GADD45B* for the same reason, so lower baseline detection in women cannot be excluded for these genes.

Genes classified as sex-specific were few and mostly reflected stronger induction in one sex rather than exclusive regulation: 41 of 45 HPC female-specific and 8 of 9 male-specific genes changed in the same direction in the other sex, and 17 of 45 and 4 of 9, respectively, were sex-neutral in PFC. Some themes nevertheless merit testing. In HPC women, translation genes and innate-signaling adaptors and modulators, including *BCL10* of the *CARD9*–*BCL10*–*MALT1* complex [72, 73], TRIF [75], *OTUD1* [69] and the cGAS cofactor *G3BP1* [97], were induced more strongly, possibly in line with the sex-dependent MG3 state [12] and the female-enriched FDAMic population [84]. In HPC men, *CXCL12* was lower while its receptor *CXCR4* was induced, and the regulatory-macrophage marker *DHRS9* was lower [55], which may indicate loss of a regulatory phenotype. In PFC, the few sex-biased genes included the anti-inflammatory regulator *ZBTB16*/PLZF, which restrains TLR-induced inflammatory programs [77] and was induced in men (+0.27) but repressed in women (−0.53). *HLA-DQB1*, induced in men only, lies in the HLA class II region, where specific alleles are associated with protection from AD and lower tau pathology [57, 58]. In addition, androgen promotes microglial clearance of amyloid-β and dampens the microglial inflammatory response to amyloid-β in vitro [98].

Together, these observations raise the possibility of sex-steroid-sensitive brakes on the microglial response in PFC. Because they rest on one or two genes, the *ZBTB16* effect in men is small, and *EDIL3* and *VWC2* may derive from ambient RNA, they should be regarded as hypotheses for targeted validation.

At the pathway level, the enrichment results mirrored the gene-level findings. The sex-neutral genes of both regions and the cross-region core converged on chemotaxis, NF-κB and apoptosis-related signaling (with IL-17 signaling enriched in the core and *TNF* signaling in PFC), whereas PFC additionally showed a strong translational component that may relate to the ribosome-biogenesis state MG3 [12]. In contrast, the male-specific, female-specific and sex-dimorphic gene sets produced few enriched terms, and those that reached significance rested on one to four genes. The absence of coherent sex-specific pathways is consistent with the view that sex differences in this contrast are quantitative modulations of a shared program rather than distinct sex-specific processes.

At the network level, prior-knowledge reconstruction annotated AP-1 family factors (JunD, JunB, Fra-2 and c-Jun), the SWI/SNF ATPase BRG1, *EGR1*/*EGR3* and *BCL6* as candidate upstream regulators of the core. The annotated TF-to-TF edges form a feed-forward architecture (c-Jun to *EGR1* to *NR4A1*, and BRG1 to *JUN*, *EGR1* and *BCL6*) with inhibitory arms that return onto the inflammatory effectors (*BCL6* onto *IL1B* and *CCL2*; *BCL3* and *ZFP36L1* onto *CCL2*). This topology is consistent with the role of JNK/c-Jun signaling in microglial inflammation identified along a human inflammatory-microglia trajectory and in *APP*/PS1 mice and BV2 microglia [80]. The network is nonetheless a database topology rather than measured TF activity: most AP-1 links are unsigned, the JunD and JunB links derive largely from one or two high-throughput studies, and several inhibitory edges contradict the observed co-induction. For the HPC sex-specific genes, the dominant network hubs (*RUNX1*, *FOXP1*) and the decoupleR TFs were not themselves sex-specific, again pointing to shared regulators acting on sex-biased targets.

The comparison with bulk proteomics [26] places these results in context rather than validating them. Only *HSPB1*, *SLC4A7* and *RASAL2* (HPC) and *APP*, *DHX15*, *IVNS1ABP*, *MORF4L2* and *TMEM30A* (PFC) changed in the same direction in both sexes at transcript and protein level, none of the sex-specific or sex-dimorphic DEGs had a same-class protein counterpart, and the core chemokine and immediate-early genes were not among the differentially abundant proteins. This is expected for a contrast between microglial states: microglia contribute a small fraction of the bulk cortical proteome, secreted chemokines and low-abundance transcription factors are seldom quantified in bulk TMT-MS brain proteomes, and transcript and protein changes in AD brain are known to be only weakly concordant [26]. The opposite directions of ribosomal protein transcripts and proteins illustrate that the bulk proteome reflects all cell types, so the absence of protein-level support should not be read as evidence against a microglial transcript change. The proteomic comparison also differs from the transcriptomic one in region (prefrontal cortex only), diagnostic definition (cogdx-based) and statistical model, and the sex-classification thresholds of the two data types are not calibrated against each other. Cell type-resolved or sorted-microglia proteomics would be required to test the sex-neutral inflammatory program at the protein level.

Several limitations remain. The nucleus-level contrast combines a microglial state difference with a diagnosis difference, and the donor-level analyses show that the state component dominates. Marker genes used for state annotation can reappear as DEGs. The donor-level models rest on 12 women and 13 men with AD in the hippocampus, and the per-state HPC contrasts on four to eight AD donors per sex, so their power to detect sex-by-condition interactions is limited, and the expression filters of the pseudobulk models excluded the most sparsely detected genes, including several high-effect core genes. Sex categories depend on per-sex statistical power, as shown by the 24 PFC sex-specific genes removed by the ≥2× rule, 21 of which had |log₂FC| within 1.5-fold in the two sexes despite nominal P > 0.5 in one sex, and by the small numbers of sex-specific genes at the donor level. Detection rates and group means were not retained from the nucleus-level analysis. The effect-size filter removed genes with intermediate effects, so the filtered lists under-represent moderate sex-neutral changes. The enrichment background was genome-wide. The networks are literature priors, and the decoupleR analysis was run on an earlier, unfiltered HPC list and is reported as exploratory only.

Immediate-early genes may partly reflect ex vivo and postmortem activation [52], and an explicit overlap with the published artifact signature was not performed.

Taken together, these findings suggest that sex should be considered as a biological variable in studies of microglia in AD, but that its effect on the inflammatory microglial response is mainly quantitative and modest at the donor level. Future research should test the hippocampal female bias of the immediate-early and chemokine genes in independent cohorts with more donors, quantify postmortem artifacts explicitly, resolve whether the shared state program differs between AD and non-AD donors in its frequency or duration rather than in its content, and validate the candidate sex-biased regulators, such as *ZBTB16*, *EDIL3*, *BCL10* and *TICAM1*, at the protein and spatial levels.

In conclusion, inflammatory microglia in the AD hippocampus and prefrontal cortex share a conserved AP-1/immediate-early–chemokine program that includes co-induced negative-feedback regulators, that keeps its direction at the donor level and that is present in non-AD donors as a microglial state program. Sex changes how strongly parts of this program are induced rather than which program is used: effects are modestly larger in men across the program in both regions, a post hoc subset of hippocampal immediate-early and *CCL3*/*CCL4* genes is induced more strongly in women without reaching significance at the donor level, and no gene shows a significant sex-by-condition interaction. The genes classified as sex-specific are best treated as quantitative hypotheses, and larger sex-balanced cohorts are needed before sex-specific microglial pathways are considered as therapeutic targets.

## AUTHOR CONTRIBUTIONS

R.A.: Analysis, Visualizations, Manuscript drafting and revision; Y.H.: Analysis, Visualizations, Manuscript drafting and revision; F.E.: Analysis, Visualizations, Manuscript drafting and revision; K.A.: Analysis, Visualizations, Manuscript drafting and revision; M.Y.: Visualizations, Manuscript drafting; All authors read and approved the final manuscript.

## ETHICS STATEMENT

This study re-analyzed de-identified, previously published data; no new human tissue was collected. The Religious Orders Study and the Rush Memory and Aging Project were approved by an Institutional Review Board of Rush University Medical Center, and all participants gave informed consent, signed an Anatomical Gift Act, and signed a repository consent allowing their data to be shared and reused. The Banner Sun Health Research Institute Brain and Body Donation Program operates under institutional approval with donor consent. Data were accessed through the AD Knowledge Portal under its data-use terms.

## CODE AVAILABILITY

The R and Python scripts used to generate all figures and tables, and the R script of the donor-level pseudobulk analyses (Section 2.9), are available at https://github.com/rana-abdlaziz/scMicroglia. The processed results on which the figures and tables are based are provided in Supplementary Tables S1– S16.

## ACKNOWLEDGMENTS

The results published here are in whole or in part based on data obtained from the AD Knowledge Portal (https://adknowledgeportal.org/). Study data were generated from postmortem brain tissue provided by the Religious Orders Study and Rush Memory and Aging Project (ROSMAP) cohort at Rush Alzheimer’s Disease Center, Rush University Medical Center, Chicago. The microglia atlas [12] was generated with support from the Cure Alzheimer’s Fund and NIH grants AG058002, AG062377, NS110453, NS115064, AG062335, AG074003, NS127187, MH119509, HG008155, RF1AG062377, RF1AG054321, R01AG054012 and GM087237, as acknowledged by its authors. ROSMAP is supported by P30AG10161, P30AG72975, R01AG15819, R01AG17917, U01AG46152, U01AG61356. The consensus TMT proteome was generated by Johnson et al. [26] from brain tissue provided by ROSMAP and by the Banner Sun Health Research Institute Brain and Body Donation Program. We are grateful to the research participants and their families, and to the investigators who generated and shared these data.

## DATA AVAILABILITY STATEMENT

The snRNA-seq data and metadata of the ROSMAP microglia atlas [12] re-analyzed in this study are available from the AD Knowledge Portal (Synapse accession syn52293417; https://www.synapse.org/#!Synapse:syn52293417). The consensus TMT proteome of the dorsolateral prefrontal cortex [26] is available from the AD Knowledge Portal (Synapse accession syn25006611). Access to both datasets requires a data use certificate through the AD Knowledge Portal. Processed results, including the donor-level pseudobulk results, are provided in Supplementary Tables S1–S16.

## SUPPORTING INFORMATION

Sex- and region-stratified single-nucleus transcriptomics reveals a shared inflammatory microglial program with sex differences in magnitude rather than identity in Alzheimer’s disease

## Supplementary figures

**Supplementary Figure S1.**
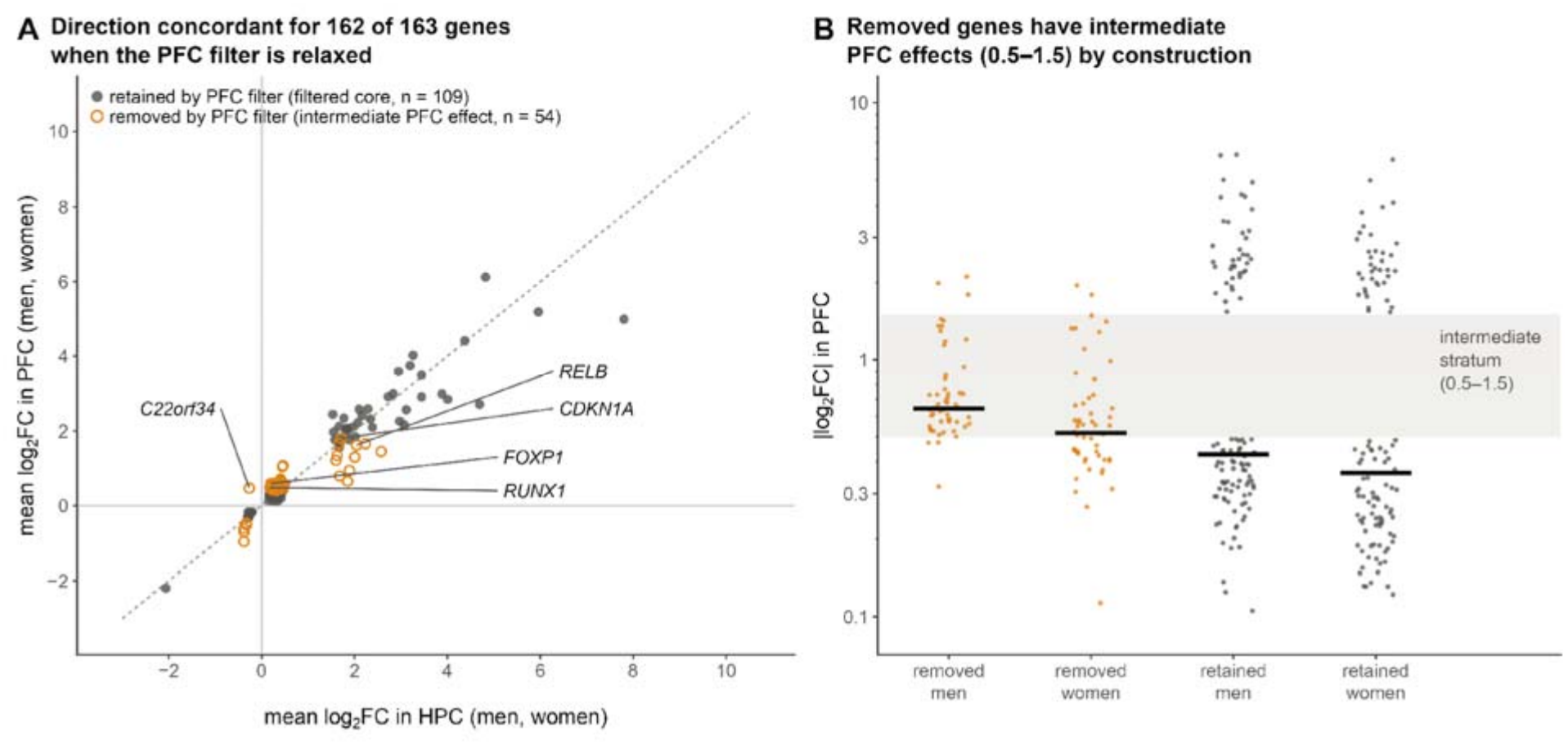
Sensitivity of the cross-region core to the PFC effect-size filter. (A) Mean log FC of men and women in HPC versus PFC for the 163 genes that are sex-neutral in HPC and in the unfiltered PFC list; filled gray, the 109 genes retained by the PFC filter (filtered core); open orange, the 54 genes removed because of an intermediate PFC effect; dashed line, identity. Direction is concordant between regions for 162 genes; *C22orf34* is the only discordant gene; *RUNX1*, *FOXP1*, *CDKN1A* and *RELB* are labeled examples of removed genes. (B) |log FC| in PFC (log scale) per sex for removed and retained genes; black bar, median; shaded band, the intermediate stratum (0.5–1.5) excluded by the filter. Source: Supplementary Table S4.

**Supplementary Figure S2.**
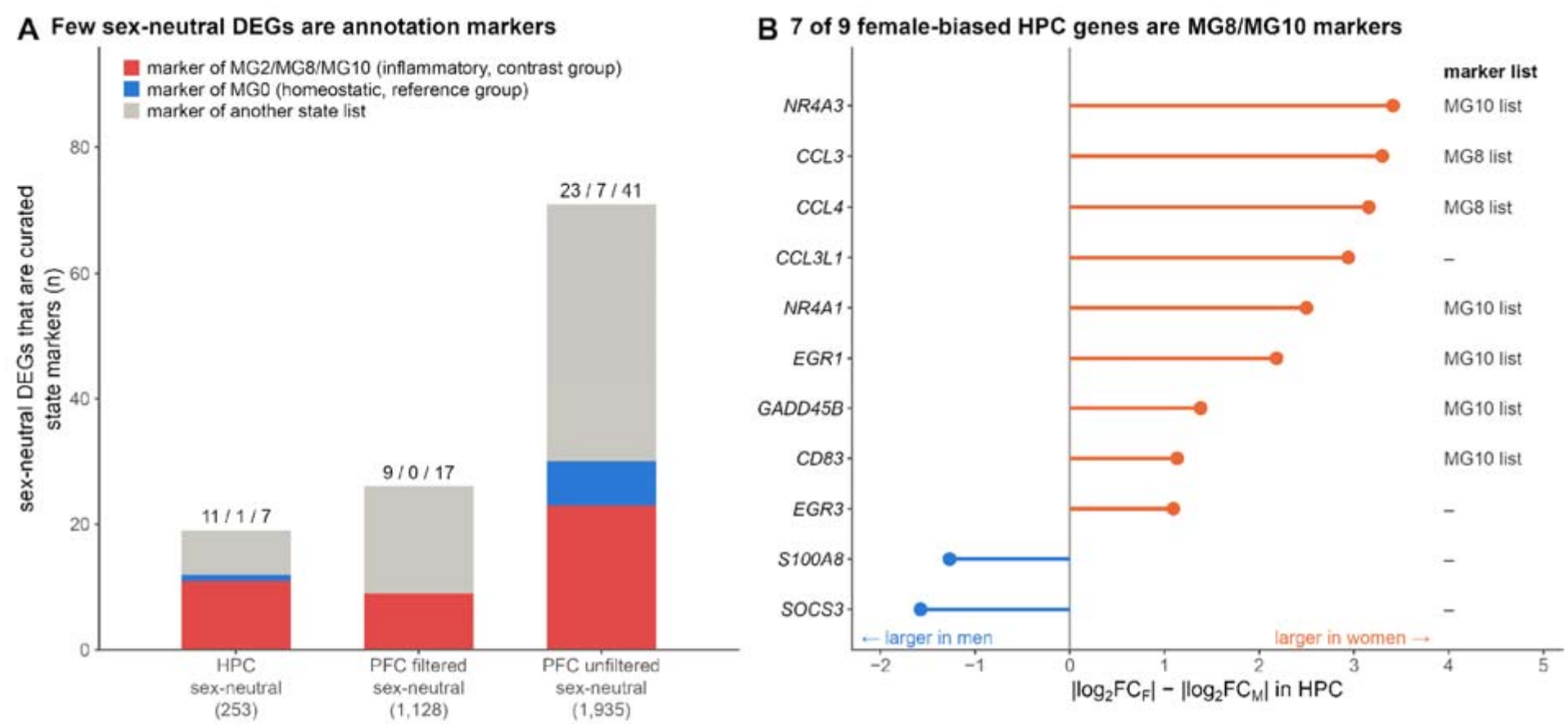
Overlap of DEGs with the curated state-marker lists (circularity check). A Number of sex-neutral DEGs that are curated markers of the pooled inflammatory states MG2/MG8/MG10 (contrast group), of the homeostatic state MG0 (reference group) or of another state list, for the HPC list (n = 253: 11/1/7), the filtered PFC list (n = 1,128: 9/0/17) and the unfiltered PFC list (n = 1,935: 23/7/41). No sex-specific or sex-dimorphic gene in the filtered lists is a curated marker. B The 11 high-effect HPC sex-neutral genes with log FC F − log FC M above 1 log_2_ unit (9 larger in women, orange; 2 larger in men, blue) and the curated marker list that contains each gene; 7 of the 9 female-biased genes are MG8 or MG10 markers. Source: Supplementary Tables S1, S2 and S5 (Block G).

**Supplementary Figure S3.**
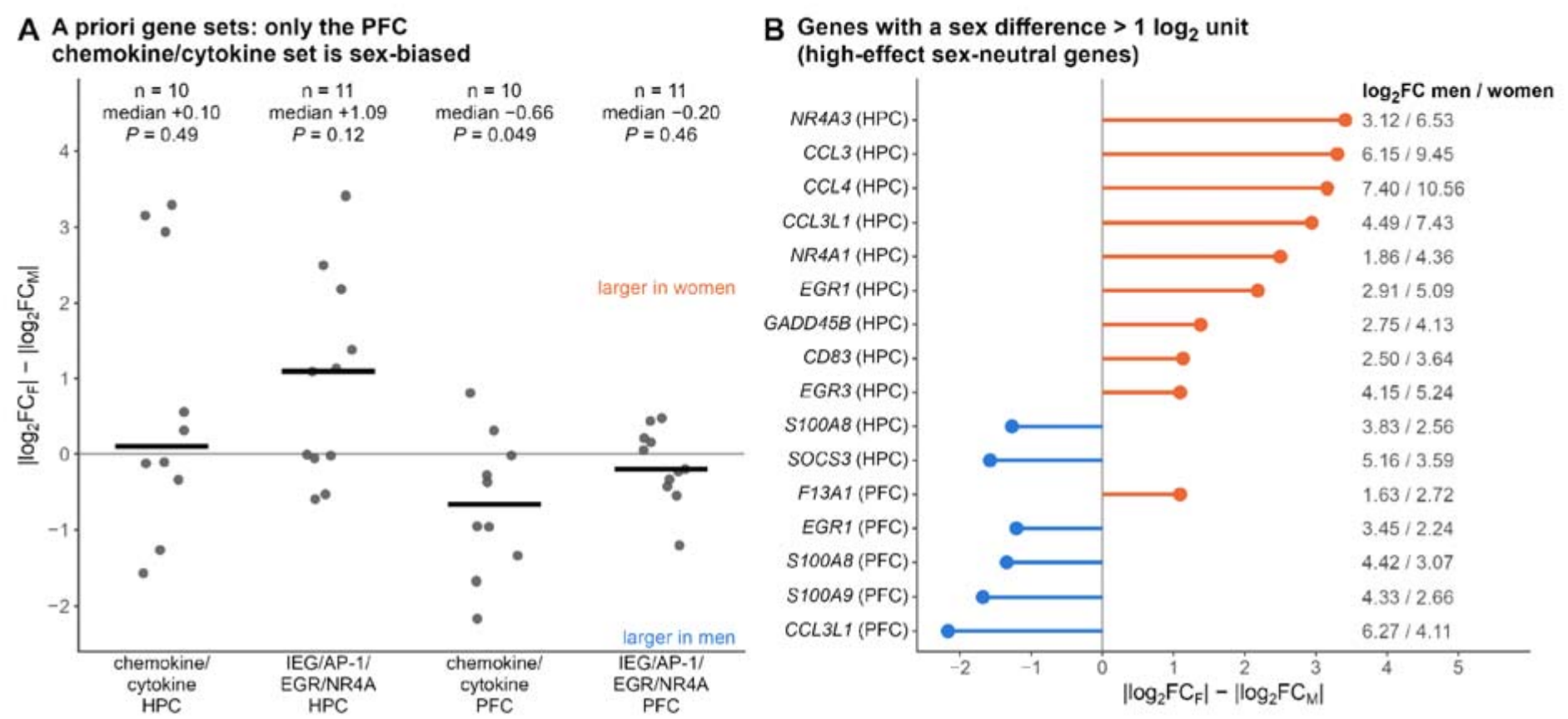
Sex bias of a priori gene sets and of individual genes with a sex difference above 1 log unit. (A) |log₂FC_F| − |log₂FC_M| of the a priori chemokine/cytokine set (n = 10; *CCL2*, *CCL3*, *CCL3L1*, *CCL4* [HPC] or *CCL4L2* [PFC], *IL1B*, *CXCR4*, *SOCS3*, *IL4I1*, *S100A8*, *S100A9*) and immediate-early/AP-1/EGR/NR4A set (n = 11, as in Supplementary Table S5 Block F) in HPC and PFC; points, genes; bar, median; headers give n, median and two-sided paired Wilcoxon signed-rank P (HPC +0.10, P = 0.49 and +1.09, P = 0.12; PFC −0.66, P = 0.049 and −0.20, P = 0.46). (B) All high-effect sex-neutral genes with |log₂FC_F| − |log₂FC_M| > 1 in HPC (n = 11) and PFC (n = 5), with log₂FC in men / women; orange, larger in women; blue, larger in men. P values are nominal and descriptive. Source: Supplementary Table S5 (Blocks A, F, G).

**Supplementary Figure S4.**
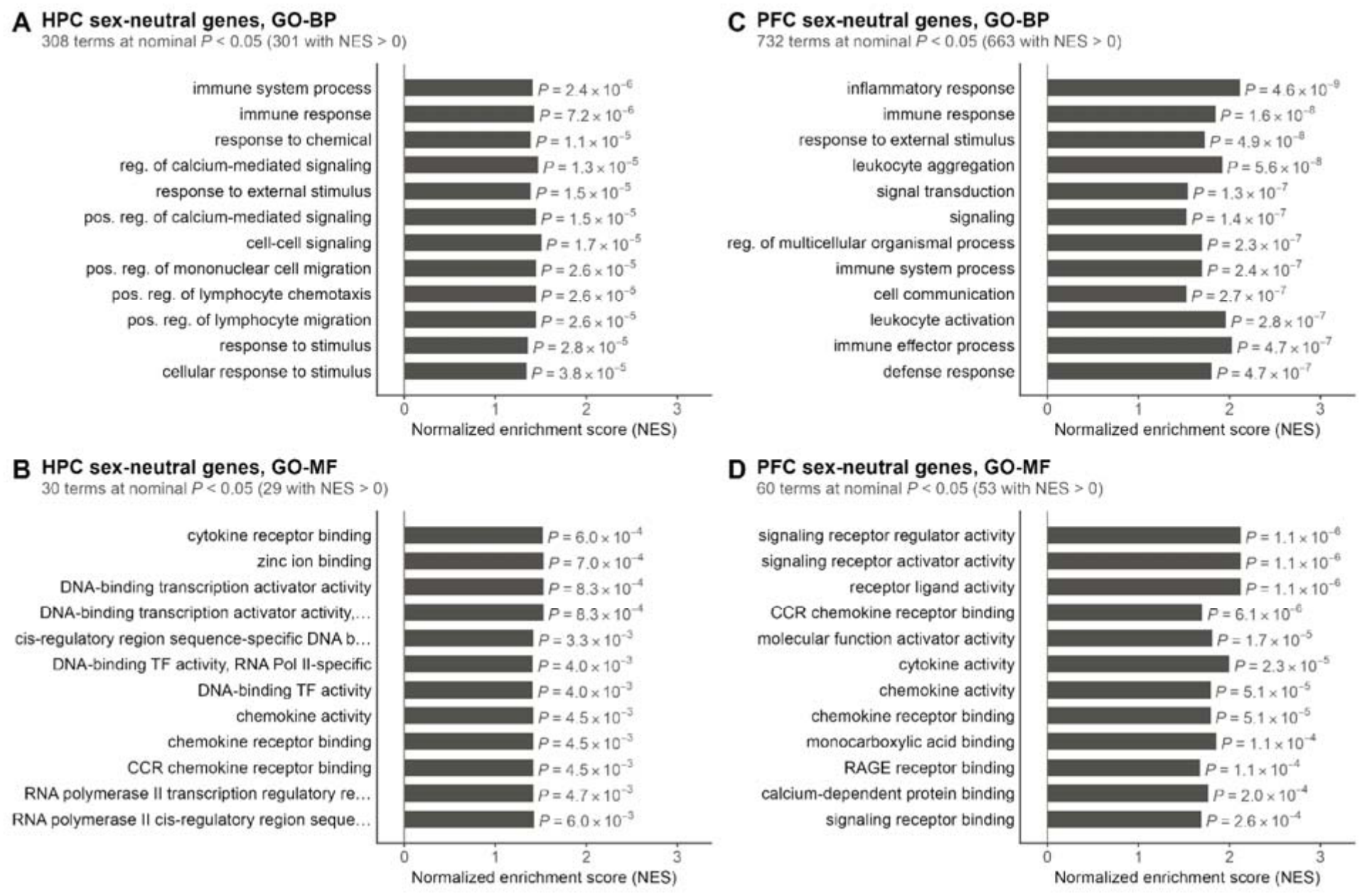
Gene set enrichment (gseGO) of sex-neutral genes. The 12 GO-BP (A, C) and GO-MF (B, D) terms with the lowest nominal P among sex-neutral genes of HPC (A, B; genes ranked by female log FC; 308 BP and 30 MF terms at nominal P < 0.05, 301 and 29 with positive NES) and PFC (C, D; 732 BP and 60 MF terms, 663 and 53 positive). Bars, NES; labels, nominal P (fgsea permutation P; not adjusted). Source: Supplementary Table S6 (Block A, gseGO rows).

**Supplementary Figure S5.**
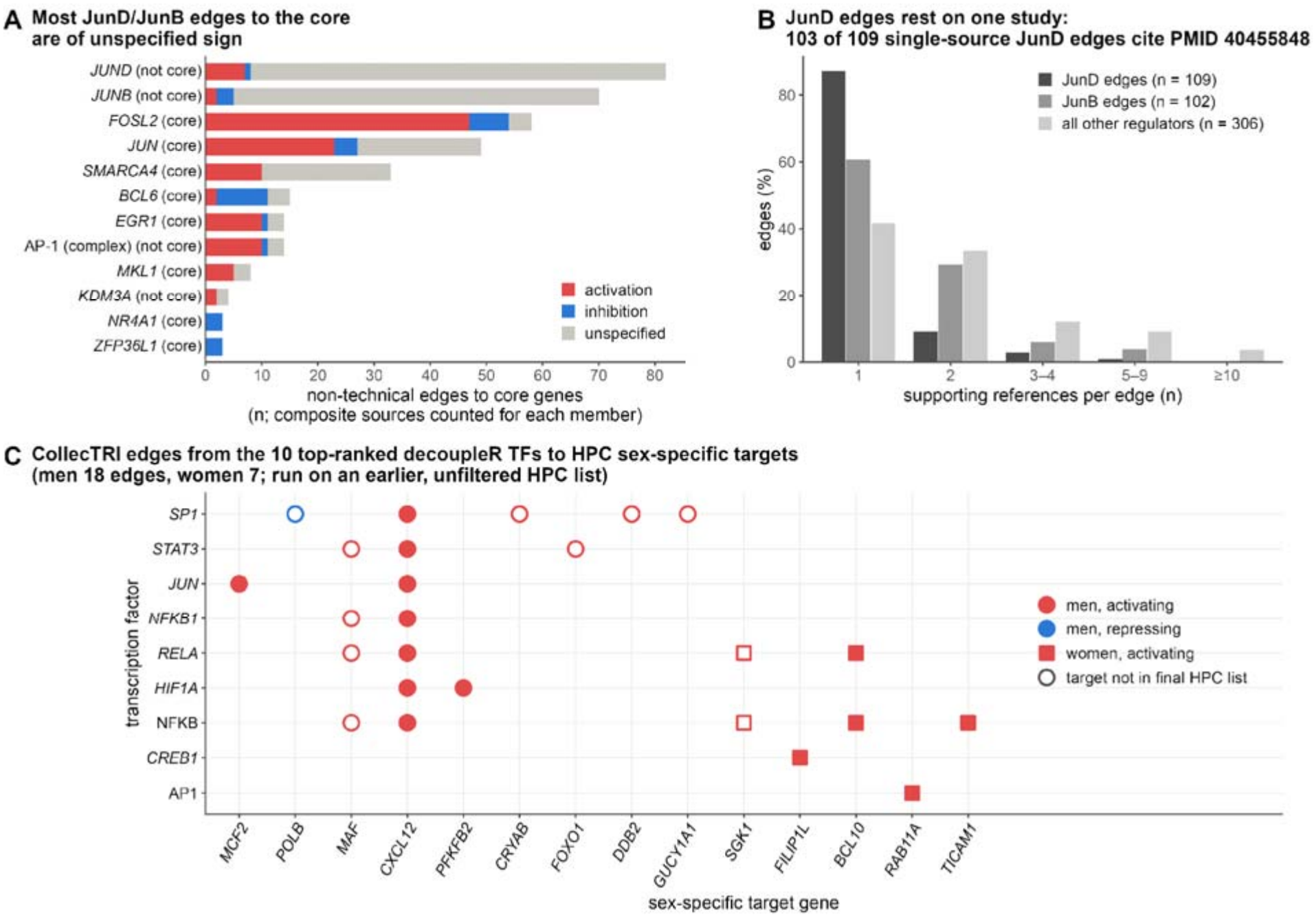
Evidence behind the prior-knowledge networks. (A) Sign composition (activation, inhibition, unspecified) of the non-technical MetaCore edges to core genes for the 12 regulators with most unique core targets; composite sources (e.g., *JUN*/*JUND*) are counted for each member; “(core)” marks regulators that are core genes. (B) Distribution of the number of supporting references per edge for single-source JunD edges (n = 109), JunB edges (n = 102) and all other non-technical edges whose source does not include JunD or JunB (n = 306; five composite JunD/JunB-source edges are not shown); 103 of 109 JunD edges cite the same high-throughput study (PMID 40455848). (C) decoupleR/CollecTRI edges from the 10 top-ranked TFs to HPC sex-specific targets (men, circles, 18 edges; women, squares, 7 edges); red, activating; blue, repressing; open symbols, targets absent from the final HPC DEG list (the analysis was run on an earlier, unfiltered list). Source: Supplementary Tables S7 and S8.

**Supplementary Figure S6.**
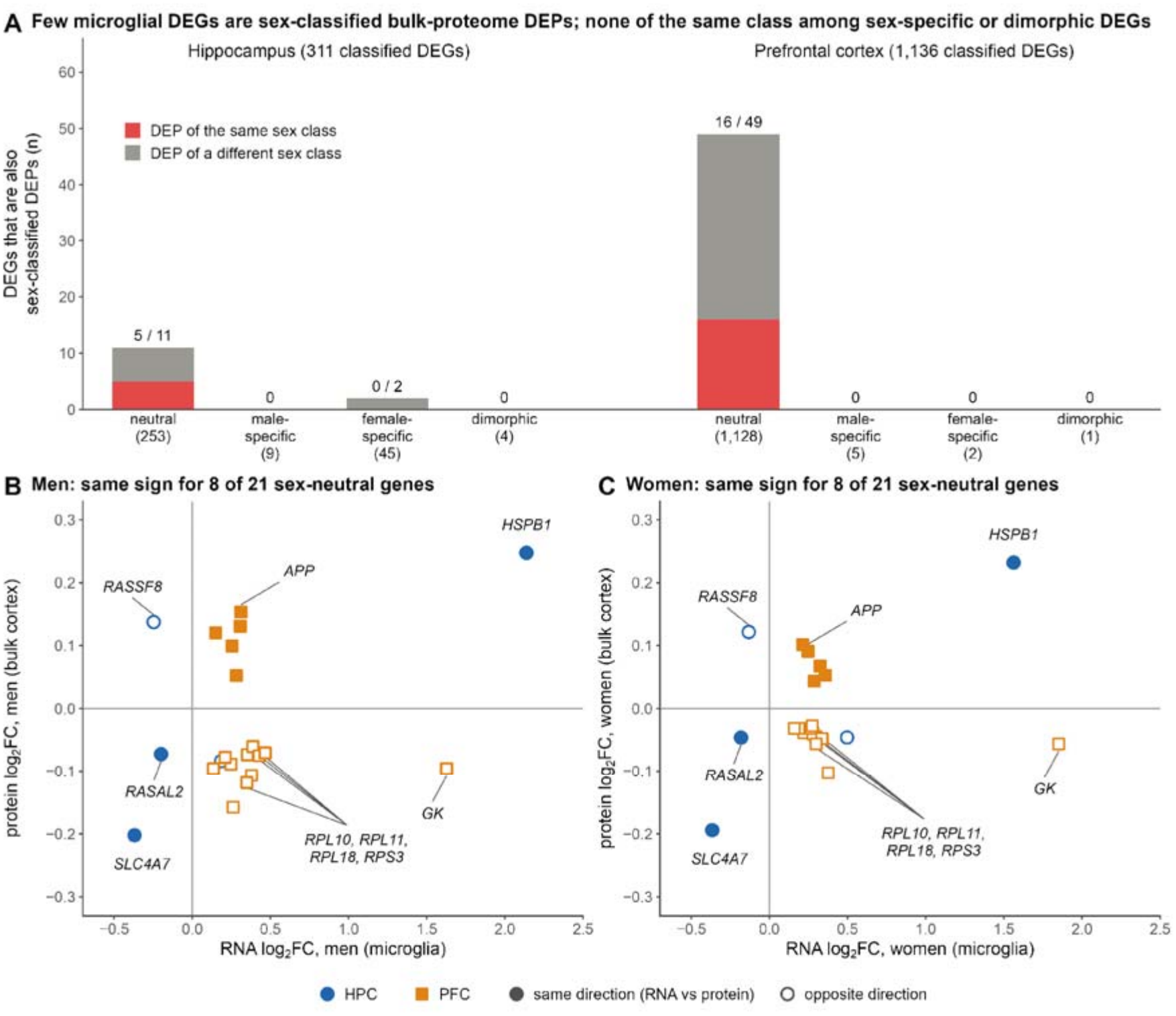
Overlap between sex-classified microglial DEGs and sex-classified bulk-proteome DEPs. (A) Number of classified DEGs of each sex class in HPC (n = 311) and PFC (filtered list, n = 1,136) that are also DEPs in the bulk prefrontal-cortex TMT proteome (560 DEPs), split into DEPs of the same sex class (red) and of a different class (gray); labels give same-class / any-class counts (unique genes) and the class sizes are shown under the axis. (B, C) Microglial log FC (inflammatory AD vs homeostatic non-AD microglia) against proteomic log FC (AD vs control, bulk cortex) for the 21 sex-neutral genes that are sex-neutral DEPs (HPC, 5; PFC, 16), in men (B) and women (C); circles, HPC; squares, PFC; filled, same direction; open, opposite direction. Genes concordant in both sexes and the discordant ribosomal protein genes and *GK* are labeled. Source: Supplementary Table S10 (Blocks A, C, D).

**Supplementary Figure S7.**
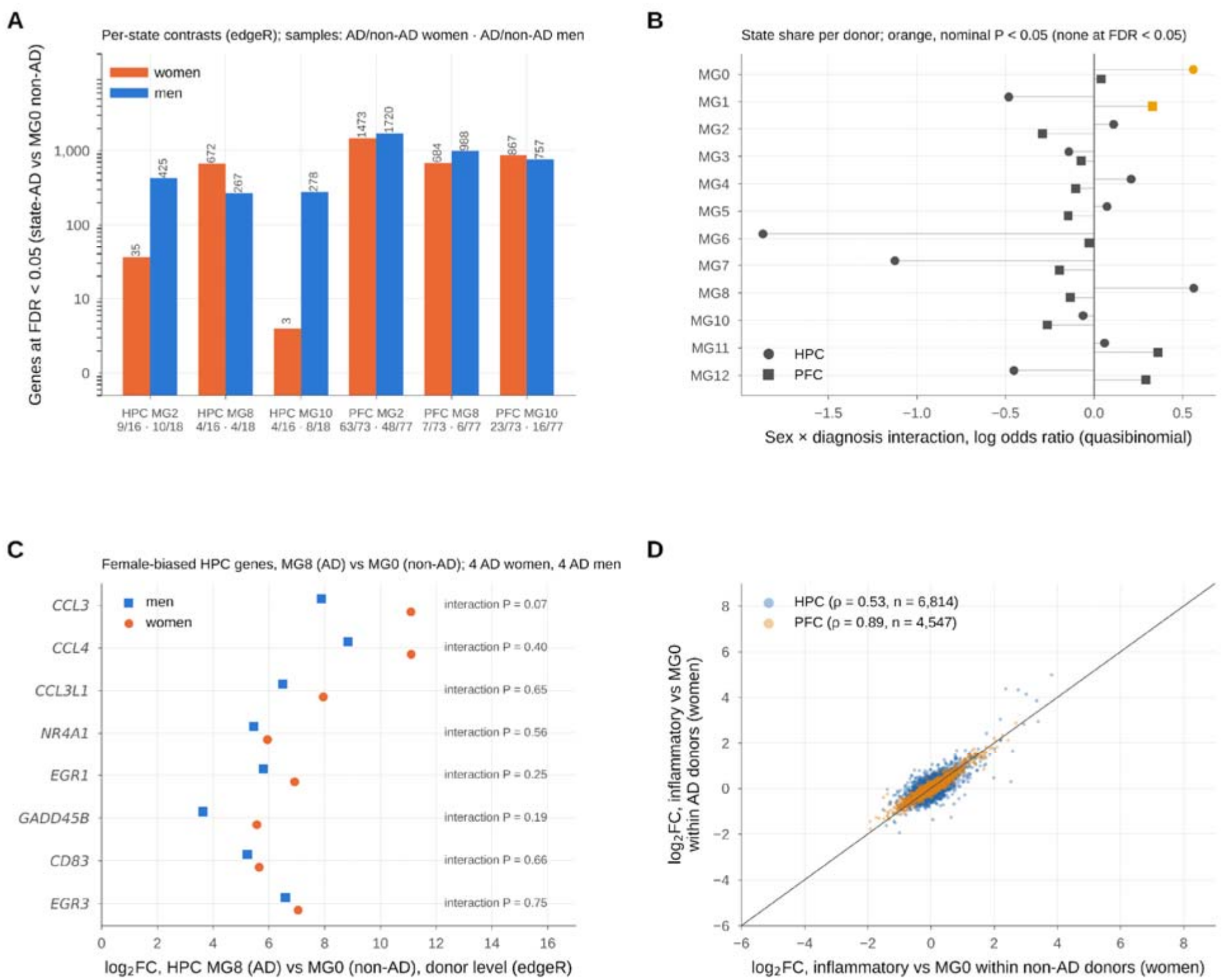
Per-state donor-level contrasts, state composition and state effects within diagnostic groups. (A) Numbers of genes at FDR < 0.05 per sex in the per-state edgeR contrasts (MG2, MG8 or MG10 nuclei of AD donors versus MG0 nuclei of non-AD donors) in HPC and PFC. The numbers of pseudobulk samples (AD/non-AD women · AD/non-AD men) are given under each state. (B) Sex-by-diagnosis interaction (log odds ratio, quasibinomial model) for the share of each state among all microglial nuclei per donor in HPC (circles) and PFC (squares). Orange marks nominal P < 0.05, and no interaction reached FDR < 0.05. (C) Donor-level log_2_FC in women and men for the eight female-biased HPC genes tested in the HPC MG8 (AD) versus MG0 (non-AD) contrast, with the nominal interaction P. (D) log_2_FC of the state contrast (inflammatory versus MG0) within AD donors against the same contrast within non-AD donors in women, for all genes of the de-confounded limma-voom model (6,814 genes in HPC and 4,547 in PFC). The diagonal is the identity, and the Spearman correlations are given in the key (in men, 0.55 in HPC and 0.86 in PFC). Source: Supplementary Tables S13, S14 and S15.

## Supplementary tables

Supplementary tables (provided as the Excel workbook Supplementary_Tables_S1-S16.xlsx; one sheet per table)

**Supplementary Table S1.** Curated marker-gene lists used for microglial state annotation. One row per state × gene (12 states; 118 rows; 112 unique genes); columns give state, state name, gene order, list size, role of the state in the DE contrast (inflammatory MG2/MG8/MG10; homeostatic MG0) and the other lists containing the gene. Module scores from these lists were z-scored per state across clusters and clusters were assigned one-to-one to states with the Hungarian algorithm.

**Supplementary Table S2.** All categorized DEGs per region. HPC filtered list (n = 311), PFC filtered list (n = 1,136) and PFC unfiltered list (n = 1,967) with log FC, P_adj and direction per sex, category, effect stratum (sex-neutral genes), core membership, state-marker lists containing the gene and a flag for P_adj stored as 0 (< 1 × 10 ³ ). Nominal P values of the other sex were not retained.

**Supplementary Table S3.** The 109 cross-region core genes in all four contrasts. log_2_FC and P_adj for HPC men/women and PFC men/women, summed log_2_FC and rank, direction in all four contrasts, effect stratum per region and overall (38 high, 71 low), curated functional group, per-region sex bias (|log_2_FC_F| − |log_2_FC_M|) and class, state-marker status and feedback-regulator flag.

**Supplementary Table S4.** Cross-region sex-neutral set without the PFC effect-size filter (n = 163). HPC sex-neutral genes intersected with the unfiltered PFC sex-neutral list; 109 retained by the filter, 54 removed because of an intermediate PFC effect (|log FC| between 0.5 and 1.5 in at least one sex); direction concordant between regions for 162 genes (*C22orf34* discordant). Columns as in S3 plus PFC filter status.

**Supplementary Table S5.** Quantitative sex-bias tests. Block A, per gene set (all/high/low-effect sex-neutral genes per region; the 109 core genes and their high/low subsets per region; a priori chemokine/cytokine [10 genes; *CCL4* in HPC, *CCL4L2* in PFC] and immediate-early/AP-1/EGR/NR4A [11 genes] sets): median |log_2_FC| per sex, median and mean |log_2_FC_F| − |log_2_FC_M|, numbers of genes larger in women/men, two-sided paired Wilcoxon signed-rank P, sign-test P, Spearman and Pearson correlations of signed log_2_FC. Block B, region contrasts (paired Wilcoxon HPC vs PFC) of the sex bias and of  |log_2_FC| per sex for the 109 core genes and the 38 high-/71 low-effect subsets. Block C, cross-contrast correlations among core genes. Block D, direction consistency of sex-specific genes in the other sex (two-sided binomial test vs 0.5). Block E, per-gene sex bias of the 38 high-effect core genes in both regions and the 11 switching genes. Block F, a priori program genes. Block G, genes with a sex difference > 1 log_2_ unit. All P values nominal and descriptive.

**Supplementary Table S6.** Enrichment results for all category lists. Block A: ORA (clusterProfiler enrichGO BP/MF, enrichKEGG; genome-wide background; Benjamini–Hochberg FDR) of the sex-neutral, female-specific and male-specific filtered lists per region and KEGG ORA of the 109 core genes; gseGO (ranked by female log FC for sex-neutral and female-specific lists, male log FC for male-specific; nominal P) — all terms with nominal P < 0.05 (4,300 rows), with member or leading-edge genes and recomputed numbers of increased/decreased member genes. Block B: GO-BP/GO-MF enrichment recomputed with org.Hs.eg.db/GO.db 3.18 for the 109 core genes and the HPC/PFC sex-dimorphic genes (387 rows; Figure 3C, E).

**Supplementary Table S7.** Curated MetaCore edges and regulator statistics for the 109-gene transcriptional network. Block A: the 528 exported interactions (163 activating, 46 inhibiting, 313 unspecified, 6 technical; 485 transcriptional regulation) with reconstructed source/target objects and HGNC symbols, mechanism, core membership, inclusion in Figure 4B, curation mode (428 pattern-matched, 100 manual), species flag, number of supporting references and PubMed IDs. Block B: per-regulator numbers of edges, edges to the core, unique core targets and signs (composite sources counted for each member).

**Supplementary Table S8.** decoupleR/CollecTRI TF-to-target edges for HPC sex-specific genes. CollecTRI edges from the 10 TFs with the lowest P (univariate linear model, minimum regulon size 5, run on the per-sex log FC of the categorized HPC list) to sex-specific targets (men 18 edges, women 7), with mode of regulation, target category, target log FC/P_adj in the listed sex, target log FC in the other sex and a flag for targets absent from the final HPC list (CRYAB, DDB2, *FOXO1*, *GUCY1A1*, *MAF*, POLB, *SGK1*; the run used an earlier, unfiltered list).

**Supplementary Table S9.** Per-gene and per-region tables of the sex-specific and sex-dimorphic DEGs. Block A, male-specific DEGs in each region (HPC 9; PFC 5; P_adj < 0.05 and |log₂FC| > 0.25 in men, nominal P > 0.5 in women) ordered by P_adj in men; ↑/↓, increased/decreased in male inflammatory-AD versus male homeostatic non-AD microglia; range of P_adj in men; number of genes with the same direction of change in women (two-sided binomial test versus 0.5; HPC 8 of 9, P = 0.039); median over genes of  |log₂FC_men| / |log₂FC_women|; number of genes that are sex-neutral in the other region. Block B, female-specific DEGs in each region (HPC 45; PFC 2; P_adj < 0.05 and |log₂FC| > 0.25 in women, nominal P > 0.5 in men) ordered by P_adj in women, with the same summary columns (HPC: 41 of 45 in the same direction in men, binomial P = 9.3 × 10⁻⁹; median [minimum] women:men  |log₂FC| ratio 2.92 [2.10]; 11 sex-neutral in the filtered and 6 in the unfiltered PFC list). Block C, sex-dimorphic DEGs in each region (HPC 4; PFC 1; P_adj < 0.05 and |log₂FC| > 0.25 in both sexes, opposite directions) with log₂FC and P_adj per sex and the category and men / women log₂FC of the gene in the other region. Block D, per-sex statistics of the male-specific and sex-dimorphic DEGs in HPC and of all sex-specific and sex-dimorphic DEGs in PFC (P_adj = 1 is the stored Bonferroni value of genes classified with nominal P > 0.5; "Absent", not in the filtered or unfiltered list of the other region). Values are derived from Supplementary Table S2.

**Supplementary Table S10.** Overlap between sex-classified microglial DEGs and sex-classified bulk-proteome DEPs. Block A, per region (HPC; PFC filtered and unfiltered lists), DEG class and sex: number of DEGs, DEPs of the same class, same-class overlap and overlapping genes with concordant direction (both sexes for sex-neutral/sex-dimorphic genes; target sex for sex-specific genes). Block B, direction concordance of all genes present in both lists regardless of class: sign agreement (two-sided binomial test against 0.5) and Spearman correlation between RNA and protein log FC, per sex. Blocks C–E, gene-level tables for HPC, PFC (filtered) and PFC (unfiltered): microglial log FC and adjusted P per sex (Supplementary Table S2), proteomic log FC and BH-FDR per sex, DEG and DEP class, same-class flag and per-sex concordance. Block F, the 109 core genes intersected with the DEP list (one gene, *CERS6*). Block G, all 560 classified DEPs (two records without a gene symbol removed; six symbols occur twice because two protein isoforms map to the same gene). Source: re-analysis of the consensus TMT proteome [26] (Section 2.8) and Supplementary Tables S2–S3.

**Supplementary Table S11.** Nuclei per microglial state, sex and diagnosis for identified donors (Block A), pseudobulk sample sizes per group with the numbers of donors contributing at least 10 nuclei (Block B) and the donor-identifier recovery (Block C). In HPC, 2,087 of 25,857 nuclei lacked a donor identifier and were excluded from all donor-level analyses.

**Supplementary Table S12.** Donor-level replication of the inflammatory-AD versus homeostatic non-AD contrast (edgeR quasi-likelihood, Section 2.9, analysis 1). Block A gives the numbers of significant genes and the donor-level categories per region, Block B the concordance between nucleus-level and donor-level log FC per category and sex, Block C the nucleus-level and donor-level statistics of all classified DEGs, and Blocks D and E all genes tested in HPC (6,295) and PFC (3,685) with log FC, P and FDR per sex and the sex-by-condition interaction.

**Supplementary Table S13.** De-confounded donor-level contrasts (limma-voom with donor as a random effect, Section 2.9, analysis 2). Block A gives the numbers of genes at FDR < 0.05 per contrast, region and sex, and Blocks B and C the log FC, P and FDR of the 18 contrasts for all tested genes in HPC (6,814) and PFC (4,547).

**Supplementary Table S14.** Per-state donor-level contrasts (MG2, MG8 or MG10 nuclei of AD donors versus MG0 nuclei of non-AD donors, Section 2.9, analysis 3). Block A gives the sample sizes and the numbers of significant genes, and Blocks B to G the per-gene results for each state and region.

**Supplementary Table S15.** Microglial state composition per donor (Section 2.9, analysis 4). Block A gives the quasibinomial tests of sex, diagnosis and their interaction for the inflammatory share, the MG8 plus MG10 share and the 12 state shares, with the FDR across the 12 state shares per region and term, and Block B the nuclei per state for each of the 66 HPC and 423 PFC donors.

**Supplementary Table S16.** The 109-gene core and the sex bias at the donor level. Block A gives the donor-level statistics of the 109 core genes in the edgeR and limma models, Block B the sex-bias tests over the core genes tested at the donor level with the region contrast, Block C the genes discussed in the text, Block D the nine post hoc female-biased HPC genes in the pooled and MG8 contrasts, and Blocks E and F the leave-one-donor-out refits (Section 2.9, analysis 5).

